# Spatial mapping reveals neuron-enriched circular RNAs in the human dorsal root ganglia

**DOI:** 10.64898/2026.12.06.771733

**Authors:** Maddy R. Koch, Nicole Bon Andrino Campomayor, Manuel Bustillos-Lopez, Jenna B. Demeter, Jeanette Montoya, Quisha J. Leyrita, Reza Ehsanian, Theodore J. Price, June Bryan I. de la Peña

**Affiliations:** Department of Anesthesiology and Critical Care Medicine, University of New Mexico Health Sciences Center, Albuquerque, New Mexico, USA; Department of Neuroscience and Center for Advanced Pain Studies, University of Texas at Dallas, Richardson, TX, USA

**Keywords:** circular RNA, dorsal root ganglion, DRG neurons, nociception, spatial transcriptomics, Xenium, *CDR1as*

## Abstract

Circular RNAs (circRNAs) are stable transcripts enriched in the nervous system, but which circRNAs human sensory ganglia express, and in which cells, is largely unknown. Here we combined total RNA sequencing of dorsal root ganglia (DRG) from 35 organ donors, analyzed with three detection algorithms, with spatial transcriptomics using a custom panel of junction-spanning probes. We define a high-confidence catalog of 30,057 human DRG circRNAs whose most abundant species are largely circular and whose profile is most similar to spinal cord and brain. In sections from ten donors, neurons contained 3.6- to 9-fold more circRNA per cell than any other cell class, and circRNA content differed between neuron subtypes. Only a small fraction of human circRNAs shared their back-splice junction with mouse or rat, whereas the most abundant circRNAs, led by *CDR1as*, were more often conserved and retained in cultured human DRG neurons. These data are available as an interactive resource.

## Introduction

Primary sensory neurons, whose cell bodies lie in the dorsal root ganglia (DRG), are the first cells to detect noxious, thermal, mechanical and pruritic stimuli, making them the starting point of nociception. These pseudounipolar neurons are heterogeneous, comprising peptidergic and non-peptidergic nociceptors, pruriceptors, thermoreceptors, mechanoreceptors and proprioceptors. Each neuronal soma is enveloped by satellite glial cells, and the ganglion also contains myelinating and non-myelinating Schwann cells, fibroblasts, and vascular and immune cells^1,2^. Because their axons can extend over a meter from the DRG, human primary sensory neurons depend heavily on post-transcriptional control of gene expression to maintain and adapt their distant terminals. Changes in this control contribute to nociceptor sensitization^3–5^. The human DRG also differs from rodent DRG in its cellular composition and in the molecular make-up of its neuronal subtypes. As a result, post-transcriptional mechanisms identified in rodents do not always translate to humans^2,6,7^. Post-transcriptional regulation in the DRG has been studied mainly through microRNAs and RNA-binding proteins. In contrast, circular RNAs, a large class of neural-enriched non-coding transcripts, remain largely unexplored in human sensory ganglia.

Circular RNAs (circRNAs) are an abundant class of covalently closed RNAs generated by back-splicing, in which a downstream 5′ splice donor is joined to an upstream 3′ splice acceptor^8^. Back-splicing is promoted by complementary sequences in the flanking introns, particularly inverted Alu repeats in primates, and by RNA-binding proteins^9–11^. Because they lack exposed ends, circRNAs resist exonucleases and are far more stable than their linear counterparts, which also makes them attractive candidate biomarkers^8,12^. circRNAs are enriched in the nervous system, are often derived from long genes, including many that encode synaptic proteins, and preferentially localize to synapses^13,14^. They can regulate gene expression by sequestering microRNAs (miRNAs) or RNA-binding proteins, by direct 3’UTR binding, or by being translated into small peptides, among other mechanisms^8^. The best-characterized example, *CDR1as* (*ciRS-7*), regulates miR-7 through dozens of binding sites, and its loss impairs synaptic function^15–18^.

A growing body of work links circRNAs to pain. In various rodent models of pain, such as diabetic and chemotherapy-induced neuropathy and arthritis, hundreds of circRNAs change in the DRG and trigeminal ganglion^19–23^, and several have been shown to drive or relieve hypersensitivity, including *circNrip1*, *circHipk3* and *circLrrc49*^24–26^. However, circRNA repertoires are only partly conserved between species^27,28^, and very little is known about which circRNAs are expressed in human sensory ganglia, in which cells, or how well rodent models and cultured human neurons represent them. We recently provided a first description of circRNAs in human DRG from six donors, showing that their number is comparable to that in spinal cord and that specific circRNAs are associated with opioid exposure^29^. That study relied on a single circRNA detection algorithm and a small sample size of bulk tissue, and therefore was limited in its statistical power and could not establish which cells express these circRNAs.

Here, we combined deep total RNA sequencing of DRG from 35 organ donors analyzed by three complementary circRNA detection algorithms with spatial transcriptomics using junction-spanning Xenium probes. We define a high-confidence catalog of 30,057 human DRG circRNAs, show that neurons contain more circRNA per cell than any other cell class in the DRG, and show that circRNA content differs between functional and transcriptomic classes. Further, we found that a large number of DRG circRNAs are not conserved in rodents. Finally, we validate that *CDR1as*, the most abundant DRG circRNA, is enriched in neurons. These data are available through an interactive resource (https://delapenalab.com/circrna-atlas/) and provide a foundation for studying circRNAs in human sensory biology and pain.

## Results

### Human DRG express tens of thousands of circRNAs with a neuronal profile

To define the circular transcriptome of human DRG, we performed total (rRNA-depleted, non-poly(A)-selected) RNA sequencing of lumbar DRG from 35 organ donors (24 male, 11 female; aged 10–68 years, median 37; **Table 1**). CircRNAs were identified through their back-splice junctions (BSJs) with three algorithms that rely on different alignment strategies: CIRI3^30^, CIRCexplorer2^31^ and find_circ^15^ (**Fig. 1a**). The three algorithms agreed on 19,157 BSJs, and each also reported several thousand unique junctions (**Fig. 1b**). Because every algorithm reports some false-positive junctions, we kept a CIRI3 junction only if it had independent support: either CIRCexplorer2 or find_circ also detected it (in at least a quarter of the donors in which CIRI3 did), or the identical junction was already well supported in the circAtlas 3.0 database^32^. We then required at least two BSJ reads in at least two donors and removed recurrent artifacts (junctions in the MHC region, at multi-mapping or small-RNA loci, or resembling linear splicing; Methods). This yielded 30,057 high-confidence circRNAs (Supplementary Table 1), 94.8% of which were exonic, arising from 6,994 host genes (**Supplementary Fig. 1a–d**).

**Table 1.** Donor characteristics.

| **Donor** | **Age (y)** | **Sex** | **Batch** | **Toxicology** | **Spatial assays** | **RIN** |
|---|---|---|---|---|---|---|
| D01 | 22 | F | 1 | Negative |  | 7.8 |
| D02 | 23 | F | 1 | Cannabinoids | Xenium, H&E | 8.7 |
| D03 | 27 | M | 1 | Cannabinoids, Cocaine |  | 7.6 |
| D04 | 39 | M | 1 | Benzodiazepines, Fentanyl |  | 8.1 |
| D05 | 51 | M | 1 | Benzodiazepines |  | 8.6 |
| D06 | 55 | M | 1 | Benzodiazepines |  | 8.6 |
| D07 | 10 | F | 2 | Amphetamines, Benzodiazepines |  | 9.0 |
| D08 | 19 | M | 2 | Benzodiazepines |  | 7.3 |
| D09 | 20 | M | 2 | Cannabinoids, Cocaine |  | 8.7 |
| D10 | 21 | M | 2 | Negative |  | 8.7 |
| D11 | 21 | M | 2 | Amphetamines, Benzodiazepines, Cannabinoids, Ethanol |  | 8.4 |
| D12 | 21 | M | 2 | Amphetamines, Cannabinoids |  | 8.9 |
| D13 | 23 | M | 2 | Negative |  | 8.0 |
| D14 | 23 | M | 2 | Amphetamines, Cannabinoids, Opiates |  | 8.5 |
| D15 | 34 | M | 2 | Amphetamines, Benzodiazepines, Cannabinoids |  | 6.8 |
| D16 | 37 | F | 2 | Negative |  | 7.7 |
| D17 | 37 | F | 2 | Amphetamines, Benzodiazepines |  | 9.1 |
| D18 | 41 | M | 2 | Cannabinoids, Cocaine |  | 7.2 |
| D19 | 42 | M | 2 | Cannabinoids, Cocaine | Xenium, H&E | 8.5 |
| D20 | 45 | M | 2 | Negative | Xenium | 7.2 |
| D21 | 47 | M | 2 | Benzodiazepines |  | 8.4 |
| D22 | 51 | F | 2 | Not performed |  | 8.6 |
| D23 | 53 | F | 2 | Benzodiazepines |  | 7.7 |
| D24 | 56 | M | 2 | Not performed |  | 8.2 |
| D25 | 59 | M | 2 | Not performed | Xenium, H&E | 8.1 |
| D26 | 63 | M | 2 | Not performed |  | 8.5 |
| D27 | 64 | F | 2 | Not performed | Xenium, H&E | 8.4 |
| D28 | 67 | M | 2 | Cannabinoids, Methadone |  | 6.3 |
| D29 | 68 | M | 2 | Not performed |  | 8.7 |
| D30 | 17 | F | 3 | Fentanyl |  | 8.1 |
| D31 | 17 | M | 3 | Fentanyl | Xenium, IHC | 7.8 |
| D32 | 28 | F | 3 | Cannabinoids, Cocaine | Xenium | 8.2 |
| D33 | 37 | M | 3 | Amphetamines, Fentanyl | Xenium, IHC | 7.2 |
| D34 | 37 | F | 3 | Amphetamines, Benzodiazepines, Fentanyl |  | 5.3 |
| D35 | 67 | M | 3 | Negative | Xenium, IHC | 6.8 |
| D36 | 48 | F | Not sequenced | Cannabinoids, Cocaine, Fentanyl | Xenium | – |

Donors are numbered by sequencing batch and then by age. Batch 1, n = 6; batch 2, n = 23; batch 3, n = 6; D36 was profiled by Xenium only and was not sequenced. Race and ethnicity are reported for the cohort as a whole (n = 36). Race: White, 22; American Indian or Alaska Native, Black or African American, Native Hawaiian or Pacific Islander, or more than one race, 4; not reported, 10. Ethnicity: Hispanic or Latino, 13; not Hispanic or Latino, 10; not reported, 13. Toxicology: terminal toxicology screen. Spatial assays: Xenium sections, with post-Xenium H&E or immunostaining (IHC). RIN: Agilent 2100 Bioanalyzer (batch 1) or 5400 Fragment Analyzer (batches 2 and 3). Sequencing metrics per library are in Supplementary Table 1 (library\_QC). –, not available.

**Figure 1.**
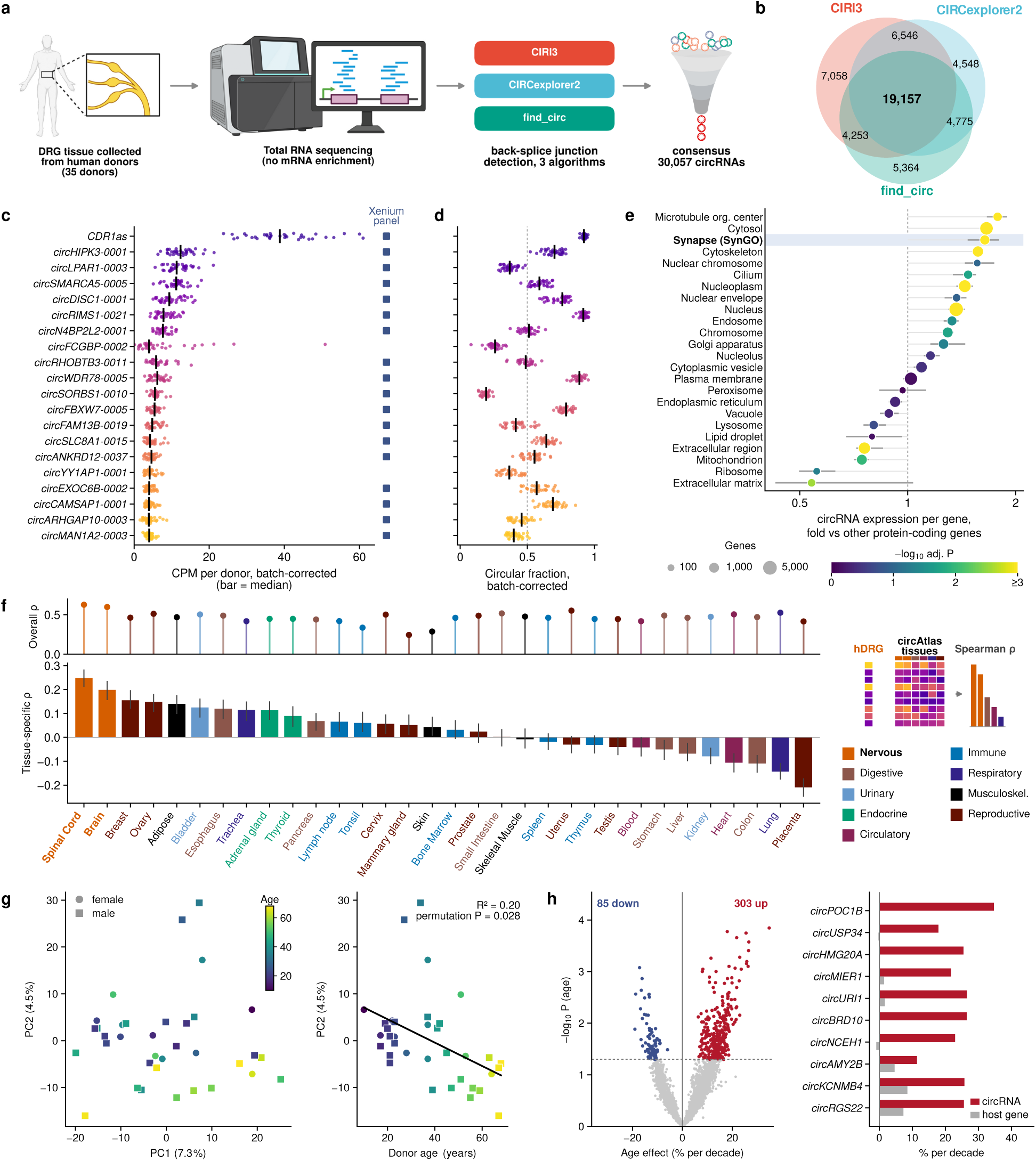
The circular transcriptome of human DRG. **a**, Study design: lumbar DRG from 35 organ donors were profiled by total RNA sequencing without poly(A) selection, and back-splice junctions (BSJs) were called with three algorithms (CIRI3, CIRCexplorer2, find_circ) and combined into a consensus set of 30,057 circRNAs (Methods). **b**, Overlap of BSJs reported by each algorithm (area-proportional Venn diagram). **c**, The 20 most abundant circRNAs; each point is one donor (batch-corrected counts per million, CPM), bars mark the median; squares indicate circRNAs represented on the Xenium panel. **d**, Circular fraction (2B/(2B + F), with B and F the back-splice and forward-splice junction reads; batch-corrected) of the circRNAs in **c**, per donor; dashed line, 0.5. **e**, circRNA expression from genes of each cellular compartment: synapse (SynGO presynapse and postsynapse genes; shaded) and every cellular-component term of the generic GO slim that applies to human cells. Fold = mean circRNA CPM per gene (summed over each gene’s circRNAs) in the set divided by that of all other expressed protein-coding genes (n = 14,842); gray bars, 95% range when calculated in each donor separately; color, −log₁₀ Benjamini–Hochberg-adjusted P (two-sided permutation test, 10,000 random gene sets of equal size; scale capped at 3); point size, number of genes in the set. **f**, Similarity of the hDRG circRNA profile to 32 circAtlas tissues. Top, overall Spearman ρ; bottom, tissue-specific ρ after removing the profile shared across tissues (mean and 95% bootstrap interval); colors indicate organ system. Schematic, right. **g**, Principal component analysis of circRNA expression after removing batch and cell-type composition (PC1–3 of marker-gene scores). Left, PC1 vs PC2 (circles, female; squares, male; color, age); right, PC2 vs donor age with least-squares line (R², permutation P from 1,000 age permutations). **h**, Left, age association of each circRNA (least-squares model of log₂ CPM with batch, sex, composition and age; effect as % change per decade); colored points, P < 0.05. Right, the ten circRNAs with the strongest positive age association (red) and the corresponding host-gene mRNA (gray); none reached FDR < 0.05. n = 35 donors throughout.

A small number of circRNAs were expressed at much higher levels than the rest. The most abundant circRNA, *CDR1as* (also known as *ciRS-7*), was detected at a median of ∼40 counts per million (CPM) across donors, three-fold higher than the next most abundant circRNAs, *circHIPK3*, *circLPAR1*, *circSMARCA5* and *circDISC1* (**Fig. 1c**). Because these circRNAs share their back-spliced exons with linear host transcripts, we estimated the circular fraction of each junction from BSJ and forward-splice-junction reads. Among the 20 most abundant circRNAs, the median circular fraction ranged from approximately 0.2 to 0.9, and most (12 of 20), including *CDR1as* (median 0.92), were predominantly circular (**Fig. 1d**), indicating that abundant DRG circRNAs are not simply by-products of highly transcribed host genes.

Previous studies have shown that circRNAs are especially abundant in neuronal tissue and that a disproportionate fraction derive from genes encoding synaptic proteins^13,14^. Among expressed protein-coding genes in hDRG, synaptic genes (SynGO) produced 1.64-fold more circRNA per gene than other genes (95% range across donors 1.47–1.80; permutation test, BH-adjusted P < 0.001), ranking third of 24 cellular compartments after the microtubule-organizing center and cytosol, whereas secretory and metabolic compartments were depleted (**Fig. 1e**). Synaptic genes are, however, nearly twice as long as other genes (median 67 vs 37 kb), and compared with genes of similar length they did not produce more circRNA (length-matched fold 1.07, donor range 0.97–1.16; P = 0.49; **Supplementary Table 2**). Their large contribution therefore likely reflects the length of synaptic genes rather than more efficient circularization: neuronal and synaptic genes are among the longest in the genome, largely because of long introns^33–35^, and circularized exons are typically flanked by long introns that contain complementary repeats^9,10,36^. Using a tissue-specific correlation that removes the signal shared by all tissues, the hDRG circRNA profile was most similar to spinal cord and brain among 32 circAtlas tissues (**Fig. 1f**).

Because circRNAs are highly stable, they have been proposed to accumulate with age in long-lived cells such as neurons, and circRNA levels rise with age in the *Drosophila* and mouse nervous system, largely independently of their host genes^36,37^. In an exploratory analysis, after removing sequencing batch and cell-type composition, the second principal component of hDRG circRNA expression correlated with donor age (R² = 0.20, permutation P = 0.028; **Fig. 1g**). Among 6,509 circRNAs, nominal age associations were more often increases than decreases (303 vs 85 at P < 0.05; permutation P = 0.18; no circRNA reached FDR < 0.05; **Fig. 1h**), and the most strongly age-associated circRNAs changed independently of their host mRNAs (**Fig. 1h**, right). Together, these data establish the human DRG as a rich source of circRNAs, whose most abundant species are largely circular, and with characteristics of neuronal tissue.

### Neurons contain the most circRNA per cell in human DRG

Bulk sequencing cannot tell which DRG cell types express a given circRNA. We therefore designed a 480-probe Xenium panel (the maximum for a custom panel) comprising 380 junction-spanning circRNA probes, 81 cell-type and subtype marker genes (two of which, *PIEZO2* and *SCN7A*, are also circRNA host genes) and 19 probes for further linear host transcripts, and applied it to DRG sections from ten donors (**Fig. 2a**). Junction-spanning padlock probes have previously been used to image eight circRNAs in a human brain section by in situ sequencing^38^, and automated design of such probes for the Xenium platform was recently introduced and applied to human heart tissue^39^, the only previous high-throughput spatial circRNA study. To our knowledge, ours is the first such study in neuronal tissue. circRNA targets were chosen from a preliminary analysis of 29 of the donors (Methods). Each circRNA was targeted by a single junction-spanning probe, so its detection was less sensitive than that of multi-probe linear transcripts. Of the 380 circRNA probes, 110 were detected above the negative-control background (total transcripts above 1.5 times the mean of the negative-control probes; Methods and **Supplementary Table 3**). The negative-control background lay mostly outside segmented cells and was under-represented in neurons (Methods), so it cannot account for the neuronal enrichment of circRNAs described below. To keep cell-type definitions independent of the circRNA measurements, cells were clustered and annotated using the marker genes only. Clustering of 570,031 segmented cells identified eight major classes: neurons, satellite glia, Schwann cells, fibroblasts, pericytes/vascular smooth muscle cells, endothelial cells, immune cells and adipocytes, in the expected arrangement of neuronal soma surrounded by satellite glia (**Fig. 2b–d**; **Supplementary Fig. 2**); 6% of cells without a clear marker profile were left unassigned. Post-Xenium immunostaining of three sections supported these assignments: peripherin protein in neurons tracked nociceptor marker mRNAs, and S100B protein in non-neuronal cells tracked satellite-glia and Schwann-cell markers (**Supplementary Fig. 2**).

**Figure 2.**
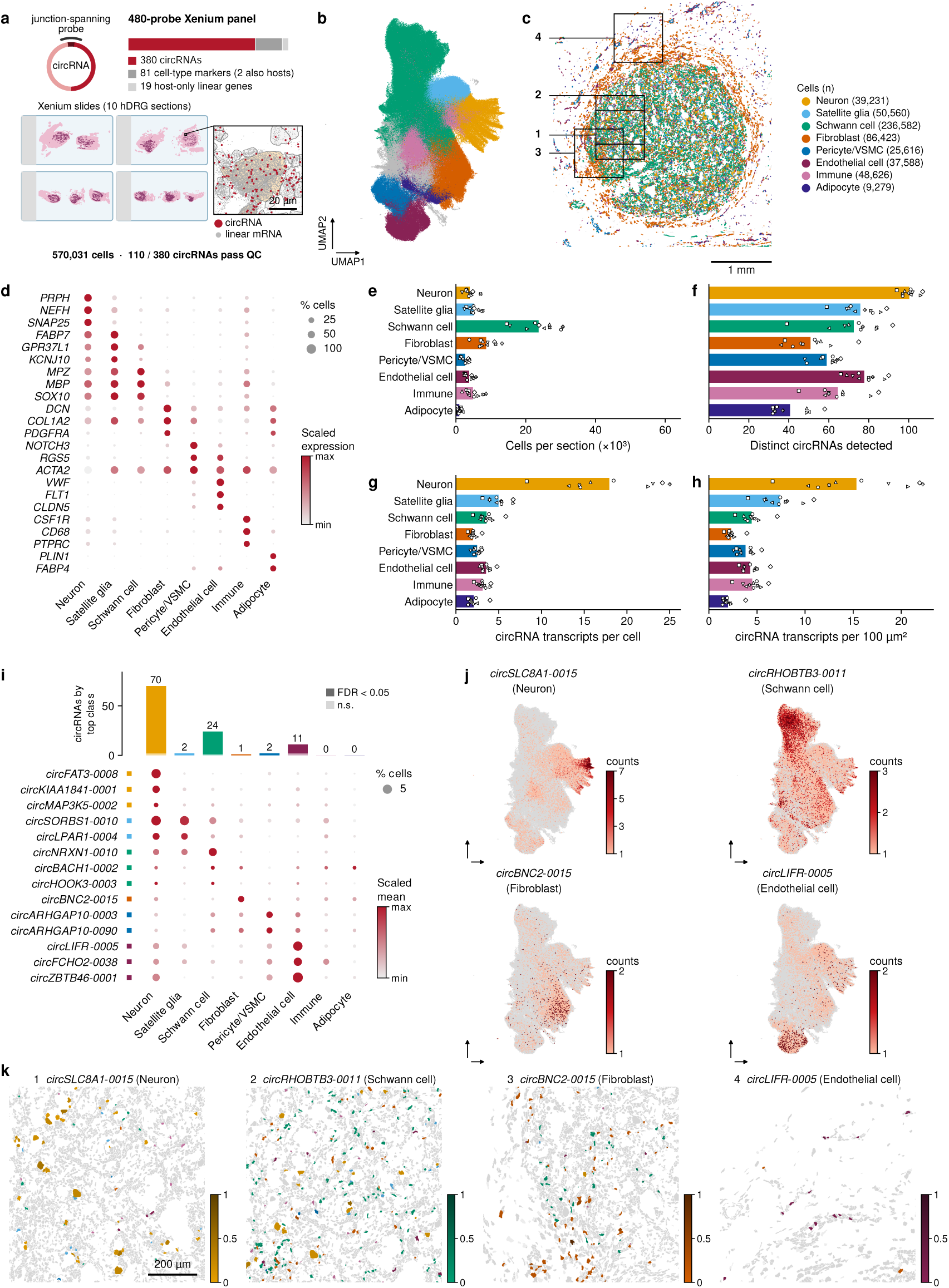
Cell-type-specific expression of circRNAs in human DRG. **a**, Xenium in situ design: a 480-probe panel with 380 probes spanning circRNA BSJs, 81 cell-type/subtype markers (two also circRNA host genes) and 19 further linear host-gene probes was applied to DRG sections from ten donors on four slides; inset, a neuron with circRNA (red) and linear mRNA (gray) transcripts. 110 of 380 circRNA probes passed quality control (total transcripts > 1.5× the mean of 14 negative-control probes; Methods); circRNA targets were selected from a preliminary CIRIquant (CIRI2) analysis of 29 donors. **b**, UMAP of 570,031 segmented cells, computed from the 81 marker genes, colored by major class; gray, unassigned (6%). **c**, The same classes in section D25; boxes 1–4, fields shown in **k**. Scale bar, 1 mm. **d**, Marker-gene expression by class (point size, % of cells expressing; color, scaled mean expression). **e–h**, Per class and section: number of cells (**e**), number of distinct circRNAs detected (**f**), circRNA transcripts per cell (**g**) and per 100 µm² of cell area (**h**); bars, mean of the ten sections; symbols, individual sections. **i**, Top, number of circRNAs whose top class (highest Wilcoxon score; Methods) is each class (dark, FDR < 0.05, Wilcoxon rank-sum test of the top class versus all other cells, Benjamini–Hochberg; light, not significant); bottom, expression of representative class-enriched circRNAs (point size, % of cells; color, scaled mean). **j**, UMAP of four class-enriched circRNAs (counts per cell). **k**, Tissue fields from **c**: expressing cells are colored by class and shaded by normalized circRNA counts (0, none; 1, highest count in the section); non-expressing cells, gray. Scale bar, 200 µm. n = 10 sections from 10 donors; unassigned cells were excluded from **e**–**i**.

Neurons expressed the largest and most diverse circRNA repertoire on the panel: 17.9 circRNA transcripts per cell (15.3 per 100 µm²), 3.6- to 9-fold more than any other class, and 103 of the 110 circRNAs (each in ≥ 1% of cells, sections pooled), compared with 44–82 in the other classes (**Fig. 2e–h**). Neurons contained the most circRNA in every section (8.3–25.0 transcripts per cell, versus at most 6.7 in other classes), and the same excess was seen with only the 95 probes selected for abundance rather than host-gene function (16.3 vs 1.9–4.6 transcripts per cell). Of the 110 circRNAs, 70 were most enriched in neurons (68 at FDR < 0.05), 24 in Schwann cells and 11 in endothelial cells (**Fig. 2i**; examples in **Fig. 2j,k**). Neuron-enriched circRNAs were no more likely than others to come from synaptic host genes (10 of 70 vs 6 of 40) and were usually less neuron-enriched than their host mRNA (12 of 15 measured pairs), so the neuronal excess reflects the overall circRNA content of neurons rather than a selection of neuronal genes.

### circRNA expression differs between transcriptomic subtypes of neurons

We next asked whether circRNA expression varies among neuron types. Recent atlases classify human DRG neurons by transcriptomic subtype^2,7,40^, so we re-clustered the 39,231 neurons and assigned each subcluster to a subtype using marker genes from the human DRG reference atlas^2^ (**Fig. 3a**). We first scored each subcluster against all 22 atlas types, but this did not separate them: for several types the distinguishing genes were not on the panel or were rarely detected, and closely related types shared their main markers (for example, the three A-PEP types were each scored mainly on *CALCA*), so their scores could not be told apart. We therefore combined closely related atlas types, pooling their marker genes, into nine subtypes that together cover 20 of the 22 atlas types (*ATF3* and C-LTMR.*CDH9* had no usable markers on the panel; Methods), and scored each subcluster against these nine. A subcluster was assigned a subtype only when its marker score clearly exceeded that of the next-best subtype, and one-fifth of neurons (7,658), mostly in subclusters with few marker transcripts, remained ambiguous (**Fig. 3b–d**). Thermoreceptors formed a distinct subtype (C-Thermo; 256 neurons) that combines the atlas cold (*TRPM8*) and *RXFP1* types; its frequent *TRPV1* (95%) and infrequent *SCN10A* (21%) detection resemble the *RXFP1* type more than the *TRPV1*-low, *SCN10A*-positive cold-sensing neurons described previously^7,41^. circRNA content was on average higher in A-fiber than in C-fiber subtypes, highest in Ab-LTMR and lowest in non-peptidergic C-NP neurons, per cell and per cell area (**Fig. 3e–h**). Beyond these differences in total content, specific circRNAs were concentrated in particular subtypes (**Fig. 3i–k**; Supplementary Table 4). *circSLC8A1-0015* was detected in 62% of Ab-LTMR neurons but in 12% of other neurons (3.9-fold after accounting for total circRNA content), and *circFAT3-0008* in 29% of A-LTMR.*CACNA1H* and 37% of Ab-LTMR neurons but in 6–8% of other neurons (4.5-fold adjusted). *circSATB1-0015* and *circZBTB46-0001* showed their highest fold enrichment in C-Thermo neurons (25% and 18% of cells; 5.1- and 2.8-fold adjusted), whereas enrichment in C-fiber subtypes was more modest (at most 2.0-fold adjusted). Of the 31 circRNAs with a significant subtype enrichment (FDR < 0.05), 19 peaked in A-PEP.*CALCA* neurons, but 14 of these were not enriched beyond that subtype’s high total circRNA content. For *SLC8A1* and *FAT3*, the host mRNAs on the panel showed the same subtype pattern, with unchanged circRNA-to-host ratios, so this specificity probably reflects host-gene expression. The same A-fiber excess in total circRNA was seen by fiber type (**Supplementary Fig. 3**).

**Figure 3.**
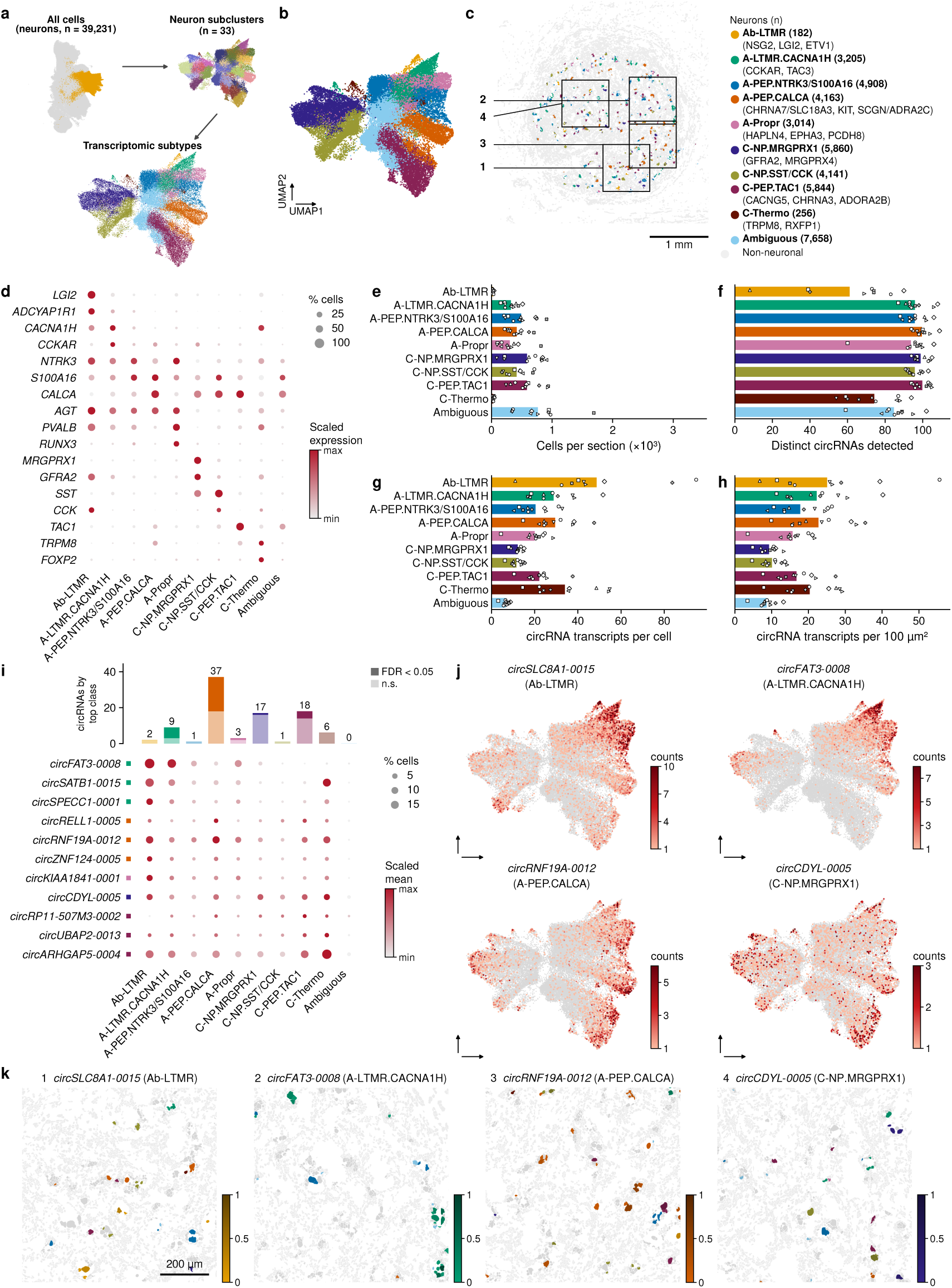
circRNA expression across transcriptomic subtypes of human DRG neurons. **a**, Neurons (n = 39,231; Fig. 2) were re-clustered into 33 subclusters, and each subcluster was assigned the subtype whose marker set it was most enriched for (marker scores z-scored across subclusters); subclusters whose best subtype led the next by < 0.3 were labeled Ambiguous. The nine subtypes combine 20 of the 22 types of the human DRG reference atlas^2^; merged atlas types are listed in the key to **c** (Methods). **b**, Neuron UMAP colored by subtype. **c**, Subtypes in section D25 (non-neuronal cells, gray); numbered boxes, windows in **k**. Key: neurons per subtype (all sections) and merged atlas types. **d**, Marker genes: dot size, % of neurons with ≥ 1 transcript; color, mean expression scaled per gene. **e–h**, Neurons per section (**e**), distinct circRNAs detected (**f**), circRNA transcripts per cell (**g**) and per 100 µm² of cell area (**h**); bars, mean of sections; symbols, sections (Ab-LTMR neurons present in 9 of 10). **i**, circRNAs by the subtype in which each is most enriched (two-sided Wilcoxon rank-sum test, subtype vs all other neurons, Benjamini–Hochberg; dark, FDR < 0.05), above the most specific significant circRNAs per subtype (size, % of neurons expressing; color, mean counts scaled per circRNA). Analyses use the 94 QC-passing circRNAs with a positive Wilcoxon score in neurons versus all other cells (Fig. 2; including the 70 whose top class was neurons). **j**, Four subtype-enriched circRNAs on the UMAP (counts per cell). **k**, The same circRNAs in section D25 (windows in **c**): expressing neurons colored by subtype and shaded by normalized counts (0, none; 1, highest in the section); other cells gray. Scale bar, 200 µm. n = 10 sections from 10 donors.

Grouping the subclusters into functional classes with core marker sets for nociceptors, mechanoreceptors, proprioceptors and pruriceptors gave a coarser but consistent picture (**Supplementary Fig. 4**). Proprioceptors and pruriceptors corresponded to A-Propr and C-NP.*MRGPRX1* neurons and nociceptors to A-PEP.*CALCA*, C-PEP.*TAC1* and C-NP.*SST*/*CCK* neurons, but half of all neurons (20,431) could not be assigned a class, and thermoreceptors could not be resolved because *TRPM8* was detected in only a minority of neurons, mostly together with nociceptor markers.

The Xenium panel also carried linear probes for 21 circRNA host genes (the 19 host-gene probes and the markers *PIEZO2* and *SCN7A*). For 14 of these, at least one circRNA passed QC (the circRNAs of the other seven did not), so we could compare 15 circRNAs with their host mRNA in the same cells (**Supplementary Fig. 5**). Three observations indicate that the junction-spanning probes detect circular transcripts rather than off-target host mRNA. First, the Xenium circular fraction ranked circRNAs similarly to the bulk circular fraction (Spearman ρ = 0.80, P < 0.001, excluding one outlier, *circNF2-0001*; ρ = 0.50 including it; **Supplementary Fig. 5a**). Second, across cell classes, circRNA counts rose less steeply than host mRNA counts (slope 0.58 on log scales, where a signal proportional to host mRNA would give 1; **Supplementary Fig. 5b**). Third, a median of 59% of circRNA-positive cells contained no host-mRNA transcript (**Supplementary Fig. 5c**), and *circSLC8A1-0015* and *circNF2-0001* were detected more often than their host mRNAs.

### The most abundant DRG circRNAs are bona fide circular transcripts

We next focused on the most abundant circRNAs, which are the most likely to be functionally relevant. Of the 20 most abundant circRNAs in bulk tissue, 18 were represented on the Xenium panel and 15 of these passed the detection threshold (*circLPAR1*, *circDISC1* and *circFBXW7* did not; **Fig. 4a**). Most were expressed in several cell classes but most strongly in neurons, with *CDR1as* the most widely and highly expressed (**Fig. 4a**). We validated eight of the most abundant circRNAs (bulk ranks 1–14; **Fig. 4b**) and show the Xenium spatial distribution of four of them (**Fig. 4c**).

**Figure 4.**
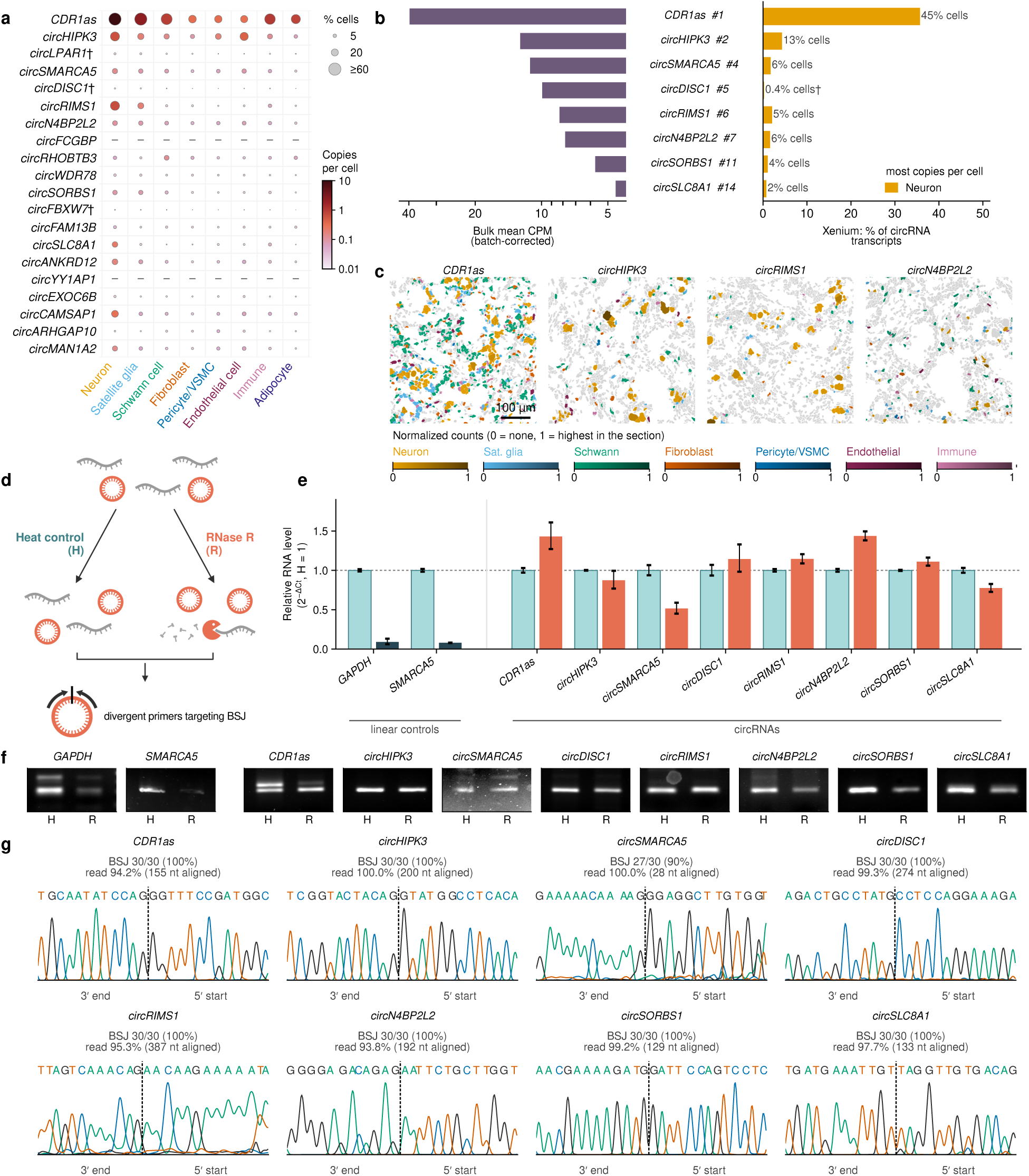
Cell-type distribution and validation of the most abundant hDRG circRNAs. **a**, The 20 most abundant circRNAs in bulk hDRG (rows, by rank) across Xenium cell classes: point size, % of cells expressing (saturating at 60%); color, mean circRNA copies per cell (log scale). †, probe below the Xenium detection threshold (shown here only); –, no Xenium probe. **b**, The eight circRNAs validated by RNase R RT-qPCR, RT-PCR and Sanger sequencing: left, bulk abundance (mean batch-corrected CPM; rank among 30,057 circRNAs); right, share of all Xenium circRNA transcripts and % of cells expressing, colored by the cell class with the most copies per cell. **c**, Section D25, 500-µm fields chosen for the highest number of expressing neurons: *CDR1as*, *circHIPK3*, *circRIMS1* and *circN4BP2L2*. Expressing cells are colored by class and shaded by normalized counts (key below); other cells, gray. Scale bar, 100 µm. **d**, RNase R assay: hDRG total RNA was treated with RNase R (R) or mock-treated without enzyme (H) and analyzed by RT-qPCR with divergent primers spanning the BSJ. **e**, RT-qPCR of the linear controls *GAPDH* and *SMARCA5* (R, dark bars) and the eight circRNAs after RNase R (R) relative to the mock control (H = 1; 2^−ΔCt). Bars, mean; error bars, 95% confidence interval of n = 3 technical replicate wells from one pool of RNA from five donors (technical precision only; not tested statistically). **f**, RT-PCR products (H, R) of the linear controls *GAPDH* and *SMARCA5* and of each circRNA (divergent primers), cropped from the raw 16-bit gel images with contrast set per crop; lanes shown mirrored so that H precedes R (on the gel, R was loaded first). **g**, Sanger sequencing of RT-PCR products across the BSJ (dashed line). For each circRNA: identity to the circAtlas-predicted junction (15 nt either side) and to the predicted circular sequence over all high-quality bases (Phred ≥ 20; local alignment).

To confirm circularity, we treated pooled hDRG total RNA (five donors) with RNase R, which degrades linear RNA, or mock-treated without enzyme as a control (**Fig. 4d**), and measured each transcript by RT-qPCR with divergent primers spanning the BSJ. RNase R reduced the linear transcripts *GAPDH* and *SMARCA5* to 9% and 8% of their levels in the control, whereas seven of the eight circRNAs remained at 78–144% of their control levels and *circSMARCA5* at 52% (**Fig. 4e**). After treatment, every circRNA was 5.7- to 16.0-fold enriched relative to *GAPDH*, and *circSMARCA5* was 6.5-fold enriched relative to its linear host transcript. Divergent-primer RT-PCR products of all eight circRNAs persisted after RNase R, whereas the products of linear *GAPDH* and *SMARCA5* were reduced (**Fig. 4f**). For *CDR1as*, a second, larger product (∼240 bp) was depleted by RNase R, indicating a linear template; its size matches the 194-bp product plus one 47-nt unit flanked by a 13-nt direct repeat (a miR-7 seed-match motif) within the amplicon, consistent with a repeat-mediated reverse-transcription artifact. The main *circSMARCA5* product (∼370 bp) was larger than the 105-bp product predicted from the primers, consistent with an additional pass around the 269-nt circle during reverse transcription, as can occur with a circular template. Sanger sequencing of these products read through the BSJ for seven circRNAs, matching the junction sequence predicted by circAtlas at all 30 positions, with 94–100% identity over the aligned sequence; the *circSMARCA5* read was short (28 high-quality nt) and matched the predicted junction at 27 of 30 positions (**Fig. 4g**). These data confirm that the most abundant circRNAs identified by sequencing are genuine circular transcripts in hDRG.

### Conservation of DRG circRNAs in rodents and in cultured human DRG neurons

Rodent models and cultured human DRG neurons are widely used to study DRG biology, so we asked how well they represent the hDRG circular transcriptome. Mouse (C57BL/6; 15 libraries) and rat (Sprague-Dawley; 10 libraries) DRG total RNA-seq were processed with the identical pipeline, and BSJs were compared after coordinate liftover using equal sample numbers (ten per species, 200 random draws; **Fig. 5a**). Only a small fraction of human circRNAs shared a matching BSJ with mouse or rat (both junction ends within 10 nt; 630 in all three species, median at ten samples per species; **Fig. 5a**; 752 when all 35 donors, 15 mouse libraries and 10 rat libraries are compared, Supplementary Table 6), whereas 34–36% of rodent circRNAs were also found in human (**Supplementary Fig. 6a**). We refer to human circRNAs without a matching BSJ in either rodent dataset as human-only, or human-specific, with respect to these datasets. Conservation increased steeply with abundance, from 5% in the least to 25% in the most abundant human decile (**Fig. 5c**), and the top 100 circRNAs of each rodent species were found in human 70–73% of the time (**Supplementary Fig. 6b**). Among the 20 most abundant hDRG circRNAs, *CDR1as* was conserved in both species and was the most abundant rodent circRNA, whereas *circLPAR1*, *circSMARCA5* and *circDISC1*, among others, had no rodent counterpart despite rodent orthologs of their host genes (**Fig. 5b,c**).

**Figure 5.**
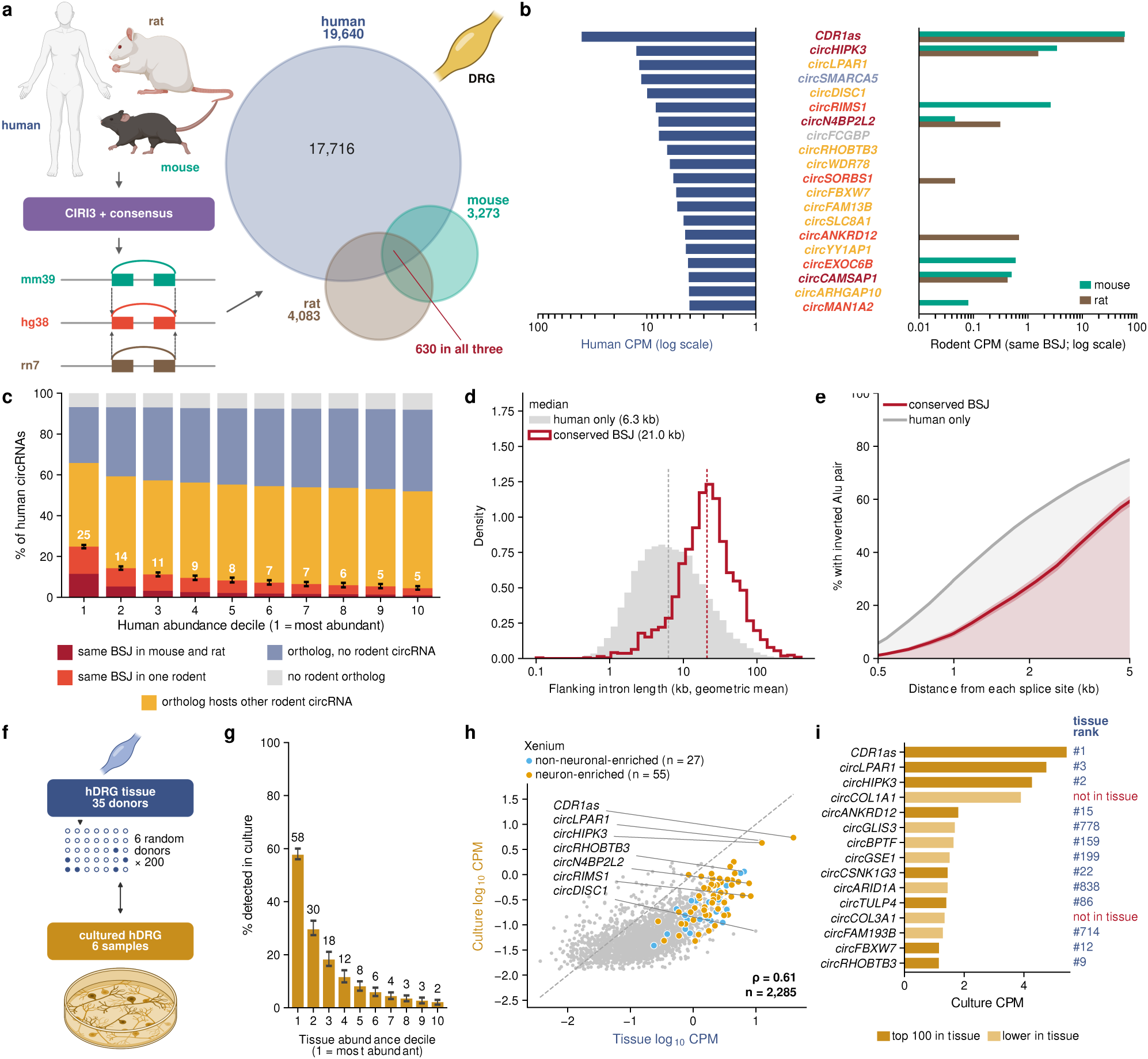
Conservation of hDRG circRNAs in rodent DRG and cultured human DRG neurons. **a**, Left, design: mouse (C57BL/6) and rat (Sprague-Dawley) DRG total RNA-seq processed with the same pipeline; BSJs compared after liftover between genomes (rn7, mm39, hg38). Right, BSJs shared between species with ten samples per species (median of 200 random draws). b, The 20 most abundant hDRG circRNAs (left, mean batch-corrected CPM of 35 donors; same circRNAs and order as Fig. 1c) and the abundance of the same BSJ in mouse (15 libraries) and rat (10 libraries) (right); name colors, conservation status in these full cohorts, with the categories of c. **c**, Conservation status of human circRNAs by abundance decile: same BSJ in both rodents or one rodent; host-gene ortholog hosts a different rodent circRNA; ortholog without a detected rodent circRNA; no rodent ortholog. Numbers, % with the same BSJ in at least one rodent (median and 95% range of 200 draws). **d**, Flanking-intron length (geometric mean of the upstream and downstream intron) of exonic circRNAs with a conserved BSJ (n = 2,357) or human-only (n = 24,478); dashed lines, medians (21.0 and 6.3 kb). **e**, Percentage of circRNAs with an inverted pair of Alu elements within the given distance of both splice sites; shading, 95% binomial confidence interval. **f**, Comparison with primary cultures of human DRG neurons from our previous study^43^ (GSE300240; 6 samples); tissue was subsampled to 6 donors (200 random draws) to match sample size. **g**, Percentage of tissue circRNAs detected in culture, by tissue abundance decile (median of 200 draws; error bars, 95% range). **h**, Abundance in culture versus tissue for circRNAs detected in both (n = 2,285; Spearman ρ); colored points, Xenium neuron-enriched (orange) and non-neuronal-enriched (blue) circRNAs; dashed line, identity. **i**, The 15 most abundant circRNAs in culture with their abundance rank in tissue; dark bars, among the 100 most abundant tissue circRNAs.

To explore why most human circRNAs are not shared with rodents, we examined features known to control back-splicing. Conserved circRNAs were flanked by much longer introns than human-only circRNAs (median of the per-circRNA geometric mean flanking-intron length, 21.0 vs 6.3 kb; area under the ROC curve 0.79; **Fig. 5d**). Long flanking introns can favor back-splicing by providing more sequence for complementary pairing and more binding sites for RNA-binding proteins that bring the splice sites together, such as quaking and muscleblind^11,42^. Unlike primate-specific Alu pairing, such mechanisms could be shared across species. Human-only circRNAs were instead more likely to have inverted Alu repeats near the splice sites: half had an inverted Alu pair within 1.8 kb of both splice sites, compared with 3.8 kb for conserved circRNAs (95% CIs 1.7–1.8 and 3.6–4.0 kb), and at 1 kb the difference remained significant after adjusting for abundance and flanking-intron length (29.6% vs 9.5%; adjusted odds ratio 0.61, P = 3 × 10⁻¹⁰; **Fig. 5e**). Both rates far exceeded those at never back-spliced exons of the same genes with similar flanking introns (6.9% and 5.0%). Because Alu elements are primate-specific, these associations suggest that part of the human DRG circular transcriptome arises from primate-specific intronic pairing, contributing to the low overlap with rodents; this remains to be tested experimentally.

We then compared hDRG tissue with primary cultures of human DRG neurons from our previous study^43^ (6 samples: 3 vehicle- and 3 botulinum neurotoxin A1-treated cultures, pooled here; single-end reads; GSE300240; **Fig. 5f**), processed with the same pipeline. Using 6-donor tissue subsets to match the culture sample size, 58% of the most abundant tissue circRNAs were detected in culture, falling to 2% in the least abundant decile (**Fig. 5g**; these subset-based rates are higher than those for deciles of the full 35-donor catalog, 43.8% and 0.4%, Supplementary Table 6, because the larger catalog contains more low-abundance circRNAs), and the abundance of circRNAs found in both correlated well (Spearman ρ = 0.61, n = 2,285; **Fig. 5h**). The most abundant circRNAs in culture were largely the same as in tissue, led by *CDR1as*, *circLPAR1* and *circHIPK3*, but cultures also contained abundant circRNAs from fibroblast collagen genes (*circCOL1A1*, *circCOL3A1*) not detected in tissue (**Fig. 5i**), consistent with the expansion of non-neuronal cells in culture (**Supplementary Fig. 6c**). Thus, the most abundant DRG circRNAs, and *CDR1as* in particular, are more likely to be represented in rodent DRG and in cultured human neurons. Abundance did not guarantee conservation, however: *circLPAR1*, *circSMARCA5* and *circDISC1*, three of the five most abundant hDRG circRNAs, had no rodent counterpart (**Fig. 5b**), and lower-abundance human circRNAs were less often detected in rodent DRG and were less likely to be represented in culture.

### *CDR1as* is the most abundant hDRG circRNA and is enriched in neurons

*CDR1as* was the most abundant circRNA in hDRG, was conserved in rodents and was the top circRNA in culture. *CDR1as* is a 1,485-nt single-exon circRNA transcribed from the *LINC00632* locus on chromosome X, antisense to *CDR1*, and carries 67 miR-7-5p seed matches (59 8-mer), compared with 123 in mouse *Cdr1as* (**Fig. 6a**). In Xenium data, *CDR1as* was detected throughout the ganglion (**Fig. 6b,c**) but was most highly expressed in neurons, where 87% of cells contained it at a mean of 10.8 copies per cell, compared with 77% of satellite glia (2.2 copies) and 21–48% of other cell classes (≤ 1.0 copies; **Fig. 6d**). We then immunostained Xenium-processed sections for peripherin (small-diameter neurons) and S100B (satellite glia and Schwann cells; **Fig. 6e**). In three whole sections, *CDR1as* density was 8–10 times the tissue average in peripherin+ somas and 6–11 times in the S100B+ satellite-glia zone around them, with no consistent difference between the two, but 4–6 times in other S100B+ tissue (**Fig. 6f**). Because the satellite-glia zone lies within 8 µm of neuronal somas, part of its CDR1as signal may come from neuronal transcripts assigned across the soma boundary. Within neurons, *CDR1as* was under-represented over the nucleus (observed/expected 0.84, versus 0.99 for the median linear transcript and 0.70 for *PRPH* mRNA; **Fig. 6g**), indicating a modest depletion from the nucleus, that is, relative cytoplasmic enrichment.

**Figure 6.**
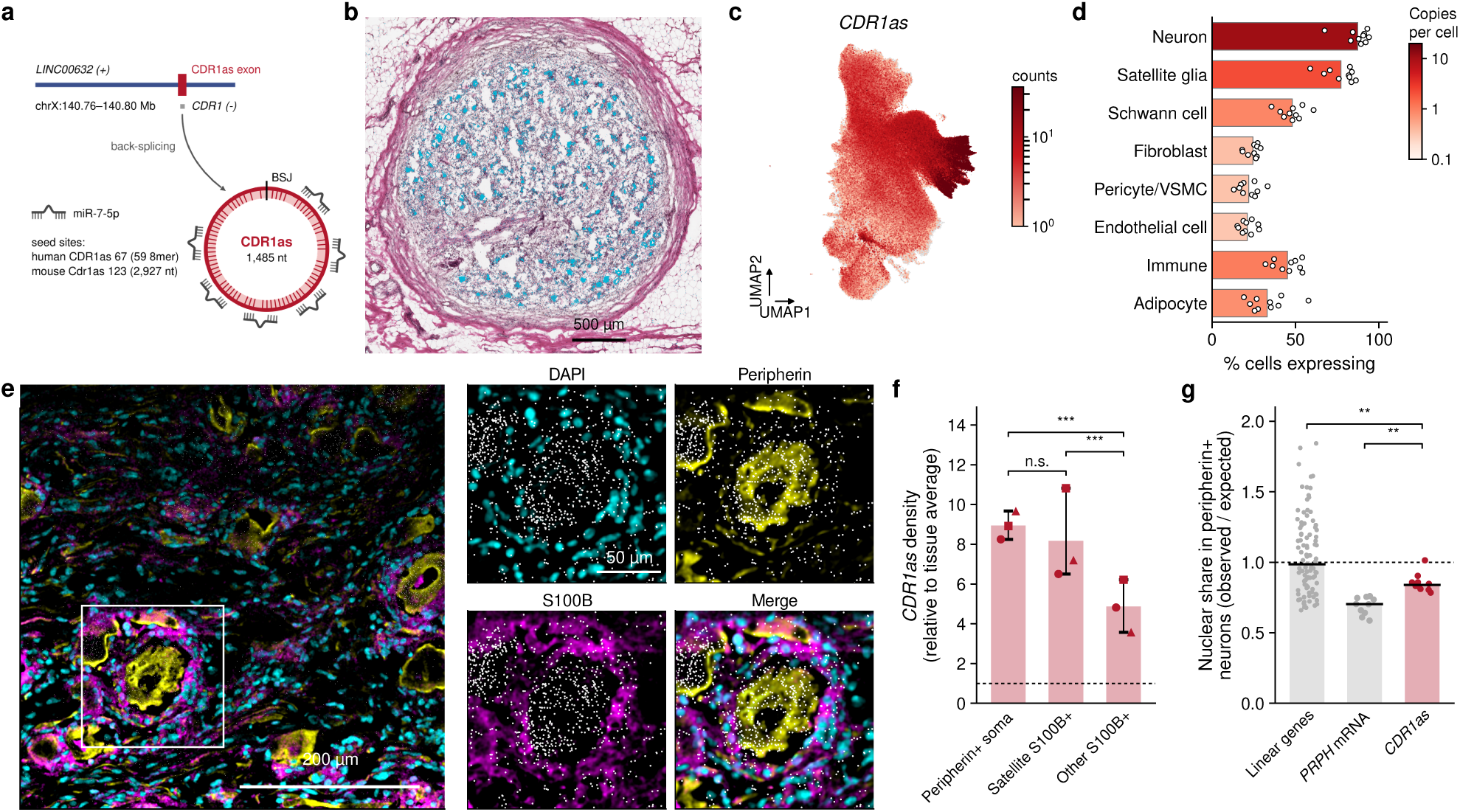
*CDR1as* is enriched in human DRG neurons. **a**, The *CDR1as* locus (chrX; *LINC00632*, antisense to *CDR1*) and the back-spliced 1,485-nt circRNA with miR-7-5p seed matches (TargetScan 7mer-m8 and 8mer; 67 in human *CDR1as*, 59 8-mer; 123 in mouse *Cdr1as*). **b**, Hematoxylin and eosin (H&E) staining of a section after the Xenium run (D25), registered to the Xenium coordinates; cyan dots, *CDR1as* transcripts. Scale bar, 500 µm. **c**, *CDR1as* counts per cell on the UMAP of all cells (Fig. 2b). **d**, *CDR1as* by major cell class: bar length, % of cells expressing (mean of ten sections; symbols, sections); bar shade, mean copies per cell (log scale). **e**, Immunostaining of a section after the Xenium run (D35; confocal) for DAPI (cyan), peripherin (yellow) and S100B (magenta); left, 480-µm field; right, the boxed peripherin+ neuron by channel; white dots, *CDR1as* transcripts. Scale bars, 200 µm and 50 µm. **f**, *CDR1as* density in immunostaining-defined compartments relative to the whole-tissue density, in three whole sections imaged on a slide scanner (D33, D35, D31): peripherin+ somas, S100B+ tissue within 8 µm of a soma (satellite-glia zone) and other S100B+ tissue; bars, mean; error bars, range; symbols, sections. Pairwise density ratios were tested by spatial block bootstrap (200-µm blocks; Holm-adjusted within section); stars are shown only when all three sections agree in direction, at the least significant section’s P. **g**, Nuclear share of transcripts in peripherin+ neurons (≥ 10 *PRPH* transcripts): fraction of a transcript’s counts over the nucleus divided by nucleus/cell area (dashed line, no bias); gray, linear genes (one point per gene, pooled over sections) and *PRPH* mRNA (per section); red, *CDR1as* (per section); bars and lines, medians. Two-sided Wilcoxon signed-rank tests over ten sections, *CDR1as* versus the per-section median of linear genes and versus *PRPH*, Holm-adjusted. **P < 0.01, ***P < 0.001; n.s., not significant. n = 10 Xenium sections from 10 donors (c, d, g) or 3 sections from 3 donors (f).

## Discussion

This study provides a high-confidence catalog of circRNAs in human DRG and, to our knowledge, the first high-throughput spatial map of circRNA expression at cellular resolution in neuronal tissue; the only earlier study of this kind mapped circRNAs in human heart^39^. We identified 30,057 circRNAs across 35 donors and confirmed the circularity of the most abundant ones. Junction-spanning Xenium probes then allowed us to assign circRNAs to cell types in intact tissue, which bulk sequencing cannot do.

The hDRG circular transcriptome has a clear neuronal character. Its tissue-specific profile was most similar to spinal cord and brain, and synaptic genes contributed a disproportionate share of circRNA expression, as in mammalian brain^13,14^. In rodent brain, circRNAs are also enriched relative to their host mRNAs in synaptosomes, synaptoneurosomes and synaptic neuropil^13,14^, and most circRNAs are enriched in synaptosomes from human frontal cortex^44^; whether DRG circRNAs are similarly transported to the central or peripheral terminals of sensory neurons is unknown. Neurons contained 3.6- to 9-fold more circRNA per cell than the other classes, had the most circRNA in every section and expressed nearly every circRNA on the panel. Neurons express many long genes with long introns^35,45^, and long flanking introns are associated with back-splicing^9,36^; their excess persisted after normalization for cell area, so it is not simply a consequence of their size. Nevertheless, distinct circRNAs were enriched in Schwann cells and endothelial cells, indicating that glial circRNAs, which have received little attention in the pain field, should also be considered. Finally, age-associated circRNAs more often increased than decreased, resembling circRNA accumulation in aging nervous systems^36,37^, although this exploratory result needs confirmation, as no individual circRNA was significant.

Within neurons, A-fiber subtypes contained more circRNA than C-fiber subtypes, independently of cell size. More informative than these differences in total content are circRNAs concentrated in particular subtypes, several of which have known neuronal roles. *circSLC8A1*, enriched in Aβ mechanoreceptors, binds Argonaute 2, carries seven miR-128 sites and is increased in the substantia nigra in Parkinson’s disease^46^; *circFAT3*, enriched in A-LTMR.*CACNA1H* and Ab-LTMR neurons, is needed for normal cortical neuron development^47^; and *circSatb1*, enriched in C-Thermo neurons, is reduced in temporal lobe epilepsy and regulates dendritic spine morphology^48^. Other circRNAs on our panel have been linked to sensory-neuron injury or pain in rodents, including *circHIPK3* in diabetic neuropathic pain^24^, *circSpidr* in DRG axon regeneration^49^ and *ciRS-7*/*CDR1as* in neuropathic pain at the spinal level^50^, and *circTulp4* controls excitatory neurotransmission and sensitivity to aversive stimuli in mice^51^. Whether these are the exact isoforms detected here, and whether their subtype-restricted expression matters functionally, remains to be tested. circRNA probes are also less sensitive than probes for linear transcripts: a circRNA can be targeted only by a single probe across its back-splice junction, with little freedom to optimize its sequence, whereas a linear transcript is detected by several probes. circRNA counts are therefore relative measures, although Xenium circular fractions ranked circRNAs similarly to bulk sequencing.

A central question for translational research is whether rodent models and cultured human neurons express the same circRNAs as human DRG. With sample sizes matched, only a small fraction of human circRNAs shared their back-splice junction with mouse or rat, whereas abundant circRNAs, led by *CDR1as*, were more often conserved. Conserved circRNAs were flanked by longer introns, consistent with the role of long flanking introns in back-splicing^9^, whereas human-only circRNAs were enriched for inverted Alu repeats near their splice sites, independently of abundance and intron length. Inverted Alu pairs promote exon circularization in minigene experiments^10,52^, and divergence of intronic SINEs has been linked to species-specific circRNA expression^27,28^. Our results extend this to the human DRG and suggest that part of its circular transcriptome arises from primate-specific intronic pairing, although this was not tested experimentally. Rodent studies are therefore best suited to abundant, conserved circRNAs, and rodent findings should be checked against the human junction and mature sequence. For example, human counterparts of the pain-associated rodent circRNAs *circNrip1* and *circHipk3* are expressed in human DRG, and *circHIPK3* is the second most abundant hDRG circRNA^24,26,29^. Cultured human DRG neurons retained most abundant tissue circRNAs but lost most low-abundance ones and gained collagen-gene circRNAs from expanding non-neuronal cells, so they are a reasonable model mainly for abundant neuronal circRNAs.

*CDR1as* stood out in every analysis. It was the most abundant circRNA in human DRG, almost entirely circular, conserved in rodents and present in nearly all neurons, where it was relatively depleted from the nucleus. In the brain, *CDR1as* binds miR-7 through its many seed matches and stabilizes it: mice lacking the *Cdr1as* locus have less miR-7 in the brain, more spontaneous excitatory synaptic transmission and impaired sensorimotor gating^16,17^. *CDR1as* is part of a larger noncoding network in which the long noncoding RNA Cyrano directs miR-7 degradation and miR-7, together with miR-671, controls *CDR1as* levels^18^. miR-7 itself has been linked to pain: miR-7a is the most strongly decreased miRNA in injured rat DRG in the late phase of neuropathic pain, and restoring it in sensory neurons normalizes their hyperexcitability and relieves pain by repressing the sodium-channel β2 subunit^53^. Its abundance and neuronal enrichment in human DRG make *CDR1as* a strong candidate regulator of primary sensory neuron function, and whether the *CDR1as*/miR-7 network contributes to nociceptor excitability or pain is an important question for future work.

circRNAs are essentially absent from current human DRG cell atlases^2,7,40^, because single-cell methods rarely capture back-splice junctions and standard spatial probes cannot distinguish a circRNA from its host. Our data add this layer to the atlas cell types, and junction-spanning probes in future panels designed around atlas subtypes could extend it to the types we could not resolve.

circRNAs remain difficult to study. A circRNA differs from its linear host transcripts only at the back-splice junction. This single short sequence is therefore the only handle for detecting a circRNA or manipulating it without affecting the host gene. Most human circRNAs also lack a rodent counterpart, which also limits animal models. Many questions remain open. These include how circRNA biogenesis is regulated in DRG neurons, which miRNAs and RNA-binding proteins circRNAs bind, which mRNAs and proteins they regulate, and whether any are translated.

Our study has several limitations. (1) The tissue came from organ donors with heterogeneous medical histories and exposures. Although batch, sex, age and cell-type composition were accounted for, residual confounding cannot be excluded. (2) Bulk sequencing of lumbar ganglia does not capture differences between spinal levels. (3) The Xenium panel was limited to circRNAs selected from a preliminary analysis, and each circRNA was detected by a single probe. Thus, spatial conclusions apply mainly to relatively abundant circRNAs. (4) Functional classes are difficult to define transcriptomically because many, possibly most, DRG neurons are polymodal^41^. About half of neurons could not be assigned a functional class. (5) The 81-gene marker panel did not resolve all 22 reference-atlas neuron types, so closely related types were merged and one-fifth of neurons could not be assigned a subtype. (6) The rodent and culture comparisons relied on available datasets that differ in sex, strain, age and sequencing format. The culture dataset also pooled vehicle- and botulinum neurotoxin-treated samples. (7) Statistical tests of the Xenium data treated cells as observations, and differences between sequencing batches were modeled with a batch covariate. (8) We validated eight abundant circRNAs experimentally in pooled RNA but did not test their functions.

In summary, the human DRG expresses tens of thousands of circRNAs, concentrated in neurons, differing between neuron classes, and largely distinct from those of rodents. This catalog and the accompanying spatial data, available as an interactive resource (https://delapenalab.com/circrna-atlas/), should help prioritize human-relevant circRNAs, guide the choice of experimental model, and support the development of circRNA-targeted approaches to pain.

## Methods

### Human DRG tissue and donors

Lumbar DRG were obtained from 37 ethically consented organ donors at the University of New Mexico Hospital in collaboration with New Mexico Donor Services, as described previously^29^. All tissue was processed within 3 h of cross-clamp and stored at −80 °C until use. The study complied with Institutional Review Board guidelines, was approved by the University of New Mexico Health Sciences Center Human Research Review Committee (approval nos. 23-205 and 25-407) and adhered to the Declaration of Helsinki. Donor characteristics are summarized in Table 1. Of the 36 sequenced donors, one (a 46-year-old female) was excluded after sequencing, before the analyses reported here, as an outlier in principal component analysis of circRNA expression: it had the highest global circRNA load and alone accounted for apparent female-biased autosomal circRNAs (for example, an *RMST* circRNA at 41 CPM versus < 1 CPM in every other donor). This left 35 donors (24 male, 11 female; aged 10–68 years). Samples were sequenced in three batches (6, 23 and 6 donors); the six batch-1 donors (D01 to D06) are the donors of our previous study^29^, reanalyzed here with the current pipeline. Xenium sections came from nine of the sequenced donors and from one additional donor (D36) whose DRG was not sequenced (Table 1). Donors are identified as D01 to D36, numbered by sequencing batch and then by age. Batch was included as a covariate in all models.

### Total RNA sequencing

Total RNA was isolated from frozen DRG tissue with the Monarch Total RNA Miniprep Kit (New England Biolabs, T2010S) according to the manufacturer’s protocol. RNA quantity and purity were assessed with a NanoDrop spectrophotometer (Fisher Scientific; OD260/280 ≥ 2.0 and OD260/230 ≥ 1.8) and integrity by Novogene on an Agilent 2100 Bioanalyzer (batch 1) or an Agilent 5400 Fragment Analyzer (batches 2 and 3); RNA integrity numbers ranged from 5.3 to 9.1 (median 8.2; Table 1). Library preparation and sequencing were performed by Novogene: ribosomal RNA was depleted from total RNA, and the remaining RNA was fragmented and used to construct strand-specific (directional) libraries, which were sequenced on a NovaSeq X Plus (Illumina) with 150-bp paired-end reads. All three batches were prepared and sequenced in this way, but batch 3 was ordered as Novogene’s ultra-low-input lncRNA-seq service and batches 1 and 2 as the standard lncRNA-seq service. After quality filtering, each library contained 45–83 million read pairs (median 57 million).

### Read processing and circRNA detection

Reads were processed with fastp v1.3.6^54,55^ (default settings, automatic adapter detection for paired-end reads) and aligned to the human genome (GRCh38 primary assembly, Ensembl release 116^56^; STAR index built with the Ensembl 115 annotation, used only as a splice-junction guide) with STAR v2.7.10b^57^ (--outSJfilterOverhangMin 15 12 12 12, --alignSJoverhangMin 15, --alignSJDBoverhangMin 15, --outFilterMultimapNmax 20, --outFilterMismatchNmax 2, --chimSegmentMin 15, --chimScoreMin 15, --chimJunctionOverhangMin 15). Reads unmapped by STAR were aligned with BWA-MEM v0.7.19^58,59^ (-T 19). Gene-level counts were obtained with featureCounts^60^ (Subread v2.0.3; paired-end fragments, reverse-stranded, Ensembl 116 annotation).

Back-splice junctions (BSJs) were detected with three algorithms. CIRI3^30^ (v1.8.0) was run on the STAR chimeric junctions and the STAR and BWA alignments, first per sample to discover candidates and then in quantification mode on the union of all candidates, producing BSJ and forward-splice-junction (FSJ) read counts for every circRNA in every donor. CIRCexplorer2 v2.3.8^31^ parsed and annotated STAR chimeric junctions against the Ensembl 116 annotation. find_circ v1.2^15^ was run on each mate separately on reads unmapped by bowtie2 v2.5.4^61^ (--very-sensitive), retaining calls flagged circular, with unambiguous breakpoints and unique anchors, and spanning ≤100 kb; counts from both mates were summed.

### Consensus circRNA set

A circRNA was considered detected by an algorithm when supported by at least two BSJ reads in at least two donors. CIRI3 junctions were retained if (i) CIRCexplorer2 or find_circ also detected the junction in at least 25% of the donors in which CIRI3 detected it, or (ii) the identical junction is listed in circAtlas 3.0 with support from at least two algorithms in at least 50 samples. The circAtlas clause^32^ retains well-established circRNAs that are missed by one of the chimeric-read-based tools; for example, CIRCexplorer2 did not detect *CDR1as*, whose internal repeats cause STAR to split its BSJ reads (*CDR1as* was retained through find_circ). Junctions were then removed if they were on non-primary chromosomes, overlapped the MHC region (chr6:28.51–33.48 Mb), had a junction sequence (50 nt either side) that aligned contiguously to the genome (BWA-MEM; ≤10 nt unaligned, ≤5 mismatches) and could therefore be explained by linear transcripts or template switching, had both junction flanks multi-mapping, or had a junction end within a small structural RNA gene (≤500 nt; snRNA, snoRNA, scaRNA, rRNA, misc_RNA and related biotypes). This produced 30,057 circRNAs (Supplementary Table 1). circRNA type and host genes were assigned from the Ensembl 116 annotation.

### Quantification, normalization and batch correction

circRNA abundance was expressed as BSJ counts per million (CPM), using the TMM-normalized^62^ library sizes of the gene-level counts so that circRNA and gene expression share a common scale (edgeR v3.32.1^63^). For descriptive analyses (abundance, ranks, circular fraction and figures), values were corrected for sequencing batch in the manner of limma’s^64^ removeBatchEffect: for each feature, log₂ CPM (prior count 2) was modeled as batch + sex + age by least squares, and only the batch component, centered across donors, was subtracted before back-transformation. Gene expression was corrected in the same way. Because batch 3 libraries also differed in read composition (median 66% versus 50–54% of reads assigned to genes) and in estimated cell-type composition, this correction may also remove any true difference in cell-type composition between batches. Statistical models used uncorrected counts with batch as a covariate.

The circular fraction of each BSJ was calculated as 2B/(2B + F), where B is the number of BSJ reads and F the number of FSJ reads at both splice sites of the back-spliced exons (each BSJ read can be compared with FSJ reads at two sites). Per-donor values required 2B + F ≥ 5, and batch correction was applied on the logit scale (pseudocount 0.5).

### Host-gene enrichment

Expressed genes were those with CPM ≥ 1 in at least 8 of the 35 donors. For each expressed gene, circRNA expression was the sum of the mean CPM of all consensus circRNAs it hosts (zero for genes hosting none). Cellular compartments were all cellular-component terms of the generic GO slim (goslim_generic) that apply to human cells (plant-specific terms and the general term ’organelle’ excluded; 23 terms), populated from human GO annotations^65,66^ (NOT-qualified and ND annotations excluded) propagated through is_a and part_of relationships. Synaptic genes were SynGO^67^ expert annotations deposited in the Gene Ontology (human, mouse and rat annotations mapped to human genes), restricted to genes annotated to the presynapse (GO:0098793) or postsynapse (GO:0098794) or their descendants. For each set, the abundance-weighted fold enrichment was the mean circRNA expression per gene in the set divided by that of all other expressed protein-coding genes (n = 14,842). Significance was assessed by a two-sided permutation test (10,000 random sets of the same size drawn from the protein-coding genes) with Benjamini–Hochberg correction^68^ across the 24 sets, and the fold was also calculated in each donor separately. To account for gene length, genes were divided into 20 bins by gene length; the expected circRNA expression of each gene in a set was the mean of the non-set genes in its bin, and permutations preserved the length-bin composition of the set. Results for all sets are given in Supplementary Table 2.

### Similarity to other human tissues

circRNA expression in human tissues was obtained from circAtlas 3.0 (downloaded 1 September 2026). Tissues with at least three samples were retained (32 tissues). To avoid dominance by highly expressed circRNAs, 2,500 circRNAs (250 per hDRG abundance decile) present in circAtlas were sampled. For each tissue, the overall similarity was the Spearman correlation between hDRG and tissue log₂ abundance; the tissue-specific similarity was the Spearman correlation after subtracting the mean profile across all tissues from both hDRG and the tissue, which removes the component shared by all tissues. Confidence intervals were obtained from 200 bootstrap resamples of circRNAs.

### Donor covariates and age

Cell-type composition was estimated for each donor from the mean z-scored expression of marker genes for neurons, satellite glia, myelinating and non-myelinating Schwann cells, fibroblasts, vascular cells, immune cells and adipocytes; the first three principal components of these scores (76% of variance) were used as composition covariates. For the age analysis (**Fig. 1g,h**), circRNAs with ≥2 BSJ reads in at least half the donors (n = 6,509) were modeled by least squares as log₂ CPM ∼ batch + sex + composition PC1–3 + age. For the principal component analysis, batch and composition were regressed out and PCA was performed on the 2,000 most variable circRNAs; the association of age with PC1–5 (maximum R²) and the imbalance between age-increasing and age-decreasing circRNAs were tested against 1,000 permutations of donor age.

### Rodent and cultured human DRG datasets

Mouse DRG total RNA-seq comprised 12 in-house samples from 8-week-old male C57BL/6 mice (6 treated with morphine at 20 mg/kg intraperitoneally once daily for 7 days and 6 vehicle-treated; procedures approved by the University of New Mexico Institutional Animal Care and Use Committee, protocol 26-201757-HSC) and 3 sham control DRG samples, each pooled from three mice, from E-MTAB-15797^69^. Rat DRG total RNA-seq comprised 6 control samples from GSE305770^70^ and 4 vehicle-treated samples from GSE235877^71^, all from Sprague-Dawley rats. Primary human DRG cultures were 6 samples from our previously published dataset GSE300240^43^ (3 vehicle, 3 botulinum neurotoxin A1, 24 h; single-end). All datasets were processed with the same pipeline, detection thresholds and consensus rules as the human tissue, against GRCm39 (Ensembl 116) for mouse, mRatBN7.2 (Ensembl 113) for rat and GRCh38 for culture. circAtlas rodent coordinates were converted to these assemblies with pyliftover.

### Cross-species comparison

Mouse and rat BSJs were converted to human coordinates with pyliftover (UCSC^72^ chain files mm39ToHg38 and rn7ToHg38; rn7ToMm39 for mouse–rat comparisons), lifting each junction end separately; a BSJ was considered conserved when both ends matched a human BSJ within 10 nt. Host-gene orthologs were obtained from Ensembl^56^. Because sample number determines how many circRNAs are detected, comparisons were repeated with equal sample numbers (10 per species, drawn at random without replacement; 200 draws), reapplying the detection threshold in each draw (median and 2.5–97.5% range). For exonic circRNAs whose back-spliced exons matched an annotated transcript, the geometric mean length of the two flanking introns was compared between conserved and human-only circRNAs. An inverted Alu pair (UCSC hg38 RepeatMasker^73^) was scored when Alus on opposite strands lay entirely within W nt upstream of the 5′ splice site and within W nt downstream of the 3′ splice site (W = 250 nt to 10 kb); conserved and human-only circRNAs were compared by logistic regression adjusting for abundance and flanking-intron-length strata. As a background, the same analysis was applied to 60,000 spans of consecutive, never back-spliced exons from the same host genes, matched for exon number, within the same intron-length strata.

For the comparison with cultured neurons, tissue sets of 6 donors were drawn 200 times to match the culture sample size, and the percentage of tissue circRNAs detected in culture was computed for each tissue abundance decile.

### Xenium in situ analysis

Freshly dissected lumbar DRG were embedded in OCT compound, frozen in isopentane on dry ice, cryosectioned at 10 µm and processed according to the Xenium fresh-frozen tissue preparation handbook (10x Genomics, CG000579): sections were fixed in 4% formaldehyde (30 min), permeabilized in 1% SDS (2 min) and cold 70% methanol (60 min), and processed for probe hybridization, ligation, rolling-circle amplification^74^, autofluorescence quenching and multimodal cell-segmentation staining (CG000749; Xenium v1 chemistry). A custom 480-probe panel (design ID 876H63) comprised 380 BSJ-spanning circRNA probes, 81 cell-type and subtype marker genes (including *PIEZO2* and *SCN7A*, which are also circRNA host genes) and 19 further linear host-gene transcripts. circRNA targets were selected from a preliminary CIRIquant^75^ (CIRI2^76^) analysis of 29 of the donors: 500 candidates were prioritized by detection in all 29 donors, batch-corrected BSJ abundance and circular-to-linear junction ratio, with additional circRNAs from pain- and neuron-related host genes, and probes passing design and off-target scores were retained (378 circRNAs plus two custom BSJ probes); CIRI3 detected 495 of the 500 candidates (abundance Spearman ρ = 0.94). Sections from ten donors on four slides were run on a Xenium Analyzer (instrument software 4.1.0.0; analysis software 4.0.2.2) with on-board cell segmentation.

Data were analyzed with scanpy v1.11.5^77^. Cells with fewer than 10 transcripts or 5 genes, or with ≥ 5% negative-control counts, were removed, and transcripts with quality value ≥ 20 were used. A circRNA probe was retained if its total count across the ten sections exceeded 1.5 times the mean total count of 14 of the 20 negative-control probes; the six probes with the highest mean quality values (≥ 36.8) were excluded before the mean was computed. 110 of 380 circRNA probes passed. Because each negative-control target comprises three to eight probes, whereas each circRNA was targeted by a single probe, this threshold is conservative per probe: all 110 passing circRNA probes exceeded the per-probe count of 19 of the 20 negative controls, and 107 exceeded all 20 (Supplementary Table 3). Transcripts of the five most abundant negative controls lay mostly outside segmented cells (59–78%, versus 32% for panel transcripts) and rarely in neurons (1–4% versus 22%), and the most abundant control was barely more frequent on lipofuscin granules than panel transcripts (1.3- versus 1.1-fold over the granule area in section D35), so this background does not reflect neuronal autofluorescence. For clustering and annotation, only the 81 marker genes were used, normalized to their own total counts, so that cell-type definitions were independent of the circRNA measurements: principal components were integrated across sections with Harmony^78^ (harmonypy v2.0.0), cells were clustered with the Leiden algorithm^79^ (igraph^80^, resolution 1.0) and visualized by UMAP^81^. Marker-set scores were the mean of per-gene z-scores within each section, and each cluster was assigned the class with the highest mean score (**Fig. 2d**); clusters with a best score < 0.25 or fewer than 50 cells were labeled unassigned. Neurons were re-clustered (Leiden, resolution 2.0) and subclusters were assigned to functional classes (nociceptor, mechanoreceptor, proprioceptor, pruriceptor; ambiguous if no class scored z ≥ 0.5) and, separately, to transcriptomic subtypes using marker genes for the 22 neuron types of the human DRG reference atlas^2^, but scoring all 22 types separately did not resolve them, because the distinguishing genes of several types were absent from the panel or rarely detected and closely related types shared their main markers. The types were therefore merged into nine subtypes with pooled marker sets, and subclusters were scored against these nine: Ab-LTMR (Ab-LTMR.*NSG2*, Ab-LTMR.*LGI2* and Ab-LTMR.*ETV1*), A-LTMR.*CACNA1H* (Ab-LTMR.*CCKAR* and A-LTMR.*TAC3*), A-PEP.*CALCA* (A-PEP.*CHRNA7*/*SLC18A3*, A-PEP.*KIT* and A-PEP.*SCGN*/*ADRA2C*), A-Propr (A-Propr.*HAPLN4*, A-Propr.*EPHA3* and A-Propr.*PCDH8*), C-NP.*MRGPRX1* (C-NP.*MRGPRX1*/*GFRA2* and C-NP.*MRGPRX1*/*MRGPRX4*), C-PEP.*TAC1* (C-PEP.*TAC1*/*CACNG5*, C-PEP.*TAC1*/*CHRNA3* and C-PEP.*ADORA2B*), C-Thermo (C-Thermo.*TRPM8* and C-Thermo.*RXFP1*), A-PEP.*NTRK3*/*S100A16* and C-NP.*SST*/*CCK*. *ATF3* and C-LTMR.*CDH9* had no usable markers on the panel and were not scored, and *ETV1* was not used because it was detected in about two-thirds of all neurons. A subcluster was assigned a subtype only if its best score exceeded the second best by ≥ 0.3 (z-score units), otherwise it was labeled ambiguous. Subtypes were then mapped to fiber types (Aβ, other A or C). For each circRNA, enrichment in each class was tested against all other cells with a Wilcoxon rank-sum test (Benjamini–Hochberg correction), and the class with the highest Wilcoxon score was taken as its top class. Because the Wilcoxon score increases with class size, the top class can differ from the class with the highest percentage of expressing cells or fold change, which we use to describe individual circRNAs in the text (Supplementary Table 4). Transcripts per cell and per 100 µm² of cell area were computed per class and section. For the 15 QC-passing circRNAs whose host gene was also on the panel, the Xenium circular fraction was C/(C + L) from circRNA (C) and host (L) transcripts pooled over all cells and was compared with the bulk circular fraction (Spearman); circRNA and host transcripts per cell were compared across the eight major classes (log₂, centered per pair; least-squares slope), and the percentage of circRNA-positive cells without a host transcript was computed. Because each circRNA has one junction probe and each host gene up to eight, these values are relative.

### Post-Xenium H&E staining and immunohistochemistry

After the Xenium run, slides were stored overnight in PBS at 4 °C. Two slides (sections D02 and D27; D19 and D25; D25 shown in **Fig. 6b**) were stained with hematoxylin and eosin according to the 10x Genomics post-Xenium H&E demonstrated protocol (CG000613), which includes removal of the Xenium autofluorescence quencher, and scanned on an Aperio AT2 slide scanner (Leica Biosystems; 20×, 0.50 µm per pixel). Sections D33, D35 and D31 on a third slide were immunostained. Sections were rinsed twice in PBS, blocked for 1 h at room temperature in blocking buffer (10% normal goat serum and 0.3% Triton X-100 in PBS) and incubated overnight at room temperature in a humidified chamber on a rocking shaker with chicken anti-peripherin (Thermo Fisher Scientific, cat. PA1-10012, 1:1,000) and rabbit anti-S100B (Proteintech, cat. 82271-8-RR, 1:500) in blocking buffer. After three 5-min washes in PBS, sections were incubated for 1 h at room temperature, protected from light, with Alexa Fluor 488-conjugated goat anti-chicken (Thermo Fisher Scientific, cat. A11039, 1:2,000) and Alexa Fluor 647-conjugated donkey anti-rabbit (Thermo Fisher Scientific, cat. A31573, 1:2,000) secondary antibodies, washed three times in PBS, treated with TrueBlack Lipofuscin Autofluorescence Quencher (Biotium; 1× in 70% ethanol), rinsed in Milli-Q water and air-dried. Sections were coverslipped in DAPI Fluoromount-G (SouthernBiotech), which was allowed to set for 24 h before the edges were sealed with nail polish. Whole sections were imaged on a Zeiss Axio Scan.Z1 slide scanner (Plan-Apochromat 20×/0.8 objective, widefield fluorescence, Hamamatsu ORCA-Flash4.0 camera; 0.325 µm per pixel; ZEN 3.1), and part of section D35 on a Zeiss LSM 800 confocal microscope (Plan-Apochromat 20×/0.8; 0.124 µm per pixel; ZEN 3.7).

### Registration and analysis of post-Xenium images

Each image was registered to the Xenium DAPI image of the same section (using DAPI, or the hematoxylin texture for H&E): a coarse match by normalized cross-correlation over the eight 90° rotations and reflections, followed by phase correlation of image tiles and a RANSAC-fitted affine transform (median residual 0.2–0.5 µm for the slide-scanner images, 1.0 µm for the confocal image and 0.7 µm for H&E). Images were resampled onto a 0.5-µm grid in Xenium coordinates, and the S100B images were corrected for spectral bleed-through. Peripherin+ somas were segmented by local adaptive thresholding of peripherin (200–8,000 µm², solidity > 0.8, eccentricity < 0.9) and required an S100B-enriched rim; S100B+ pixels within 8 µm of a soma formed the satellite-glia zone, and the remaining S100B+ pixels formed other S100B+ tissue. *CDR1as* density in each compartment (Xenium transcripts with quality value ≥ 20 per µm²) was expressed relative to the whole-tissue density, and compartments were compared by spatial block bootstrap (200-µm blocks, 200 resamples; normal-approximation two-sided P, Holm-adjusted within section^82^). For each Xenium cell, the mean background-subtracted peripherin and S100B signal within its segmentation boundary was converted to a within-section normal score, and each gene’s counts were regressed on this score (Poisson regression with section as a covariate, log total counts as offset and heteroskedasticity-robust (Huber–White, HC0) standard errors) in sensory neurons for peripherin and in non-neuronal cells for S100B. The nuclear share of each transcript in peripherin+ neurons (Xenium neurons with ≥ 10 *PRPH* transcripts and a segmented nucleus) was the fraction of its counts overlapping the nucleus divided by the nucleus/cell area ratio, per section; *CDR1as* was compared with the per-section median of linear genes (≥ 20 transcripts) and with *PRPH* by Wilcoxon signed-rank tests over the ten sections (Holm-adjusted).

### RNase R treatment and RT-qPCR

Total RNA from five donors was pooled, and equal amounts (3 µg) from the pool were incubated with RNase R (NEB M0100; 1 U per µg RNA, diluted to 2 U µl⁻¹ in 1× reaction buffer) or without enzyme (mock control, H; same buffer and incubation, water in place of enzyme) at 37 °C for 20 min. Because RNase R degrades linear reference mRNAs, R and H were not normalized to a reference gene; equal RNA input from a single pool served as the normalization. Each digest was reverse transcribed directly, without cleanup, in five 20-µl reactions with LunaScript RT SuperMix (NEB), which were pooled and diluted to 240 µl. qPCR was performed in 10-µl reactions with Luna Universal qPCR Master Mix (NEB), 0.25 µM of each primer and 2 µl (circRNAs) or 1 µl (*GAPDH*) of diluted cDNA, in triplicate wells, on a CFX Connect Real-Time PCR Detection System (Bio-Rad) with a melt-curve step to confirm a single product. Divergent primers spanning each BSJ and primers for linear *GAPDH* and *SMARCA5*, with expected product sizes, are listed in Supplementary Table 5. For each target, the change after RNase R was calculated as 2^−ΔCt with ΔCt = Ct(R) − Ct(H) from the mean of n = 3 technical replicate wells, and enrichment relative to *GAPDH* from ΔΔCt = ΔCt(circRNA) − ΔCt(*GAPDH*). Because all reactions came from one RNA pool, these values reflect technical reproducibility and were not tested statistically. No-template (water) controls were included for every primer pair.

### RT-PCR, gel electrophoresis and Sanger sequencing

End-point PCR was performed on the same R and H cDNA and on a no-template control in 25-µl reactions with GoTaq Colorless Master Mix (Promega M7132), 1 µM of each primer and 5 µl cDNA (95 °C for 2 min; 40 cycles of 95 °C for 30 s, 55 °C for 30 s and 72 °C for 1 min; 72 °C for 5 min). Products (5 µl) were separated on 2% agarose gels in 1× TAE containing SYBR Safe (1:10,000; Thermo Fisher S33102) at ∼100 V alongside a 50-bp DNA ladder (NEB N3236) and imaged on a ChemiDoc MP Imaging System (Bio-Rad) with blue epi-illumination (excitation 460–490 nm) and a 532/28 nm emission filter. Gels were imaged as 16-bit raw images, and the crops shown in **Fig. 4f** were contrast-adjusted linearly per crop. The remaining H product was purified with the DNA Clean & Concentrator kit (Zymo Research) and Sanger-sequenced with the forward primer (Eurofins Genomics). Chromatograms (ABIF) were parsed in Python. For each circRNA, the 30-nt junction predicted from the circAtlas 3.0 mature sequence (15 nt either side of the BSJ; for *circSMARCA5*, the spliced sequence of exons 15 and 16 of *SMARCA5* transcript ENST00000283131, because the circAtlas sequence retains the intron) was located in the read (≤3 mismatches, either orientation), and overall identity was computed by Smith–Waterman local alignment^83^ (match +2, mismatch −3, gap −5) of all bases with Phred quality ≥ 20 against the predicted circular sequence.

### miRNA binding sites

Conserved miRNA families and seed sequences were taken from TargetScan 8.0^84^. 8-mer and 7mer-m8 seed matches were counted on the spliced circular sequence (with the junction spanned) of human *CDR1as* (circAtlas 3.0) and on mouse *Cdr1as* (GRCm39).

## Statistics

Statistical tests, sample sizes and multiple-testing corrections are given in the figure legends and above. All tests were two-sided unless stated otherwise. Analyses were performed in Python 3.11 (numpy 2.4.6^85^, pandas 2.3.3^86^, scipy 1.17.1^87^, statsmodels 0.15.0^88^, scanpy 1.11.5) and R 4.0.5 (edgeR 3.32.1).

## Data availability

The hDRG total RNA-seq and Xenium data generated in this study will be deposited in public repositories, with raw sequencing data from human donors under controlled access, and accession numbers will be provided in the published version of this article; until then, they are available from the corresponding author upon reasonable request. The circRNA catalog and the Xenium circRNA data can be explored in the interactive resource at https://delapenalab.com/circrna-atlas/, and Supplementary Tables 1–6 accompany this preprint. The public datasets analyzed are available from ArrayExpress (E-MTAB-15797^69^) and GEO (GSE305770^70^, GSE235877^71^ and GSE300240^43^), and circAtlas 3.0^32^, SynGO^67^, the Gene Ontology^65,66^ and TargetScan 8.0^84^ are publicly available.

## Code availability

Analysis code (circRNA detection and consensus pipeline, Xenium and image analysis, and figure scripts) will be deposited on GitHub and archived at Zenodo with a DOI in the published version of this article; until then, it is available from the corresponding author upon request.

## Acknowledgements

This work was supported by NIH grants P20GM121176 (NIGMS; UNM Autophagy, Inflammation and Metabolism (AIM) Center of Biomedical Research Excellence), R03TR005864 (NCATS) and U19NS130608 (NINDS; PRECISION Human Pain Network; T.J.P.), and by the Department of Anesthesiology & Critical Care Medicine Research Endowment, University of New Mexico Health Sciences Center. This work used AIM Center cores funded by NIH grant P20GM121176, and the Human Tissue Repository & Tissue Analysis Shared Resource (RRID:SCR_028919) and the Analytical and Translational Genomics Shared Resource of the UNM Comprehensive Cancer Center, supported by the NCI Cancer Center Support Grant (CCSG) P30CA118100. The content is solely the responsibility of the authors and does not necessarily represent the official views of the National Institutes of Health. We would like to thank New Mexico Donor Services and further extend our deepest gratitude to the organ donors and their families, whose generous contributions made this study possible. We would also like to thank the UNM Center for Advanced Research Computing, supported in part by the National Science Foundation, for providing the high-performance computing resources used in this work.

## Tables and supplementary items

**Table 1 | Donor characteristics.** The 35 sequenced organ donors and one donor profiled by Xenium only (D36): donor ID, age, sex, sequencing batch (batch 1, n = 6; batch 2, n = 23; batch 3, n = 6), terminal toxicology (performed in 30 of the 36 donors), spatial assays on the donor’s DRG (Xenium, with post-Xenium H&E or immunostaining) and RNA integrity number (RIN; Agilent 2100 Bioanalyzer or 5400 Fragment Analyzer, by batch). Race and ethnicity are reported for the cohort as a whole in the table footnote. Sequencing metrics per library (read pairs after filtering, % uniquely mapped, gene-assigned reads and circRNAs detected) are in Supplementary Table 1.

**Supplementary Table 1 | hDRG circRNA catalog.** All 30,057 consensus circRNAs: coordinates, strand, type (exonic/intronic/intergenic), host gene and biotype, genomic span and spliced length, circAtlas ID, detecting algorithms and number of donors per algorithm, circAtlas support, donors detected, mean and median CPM (raw and batch-corrected), circular fraction (raw and batch-corrected), abundance rank, Xenium probe and QC status, rodent BSJ match and host-ortholog status, and detection and abundance in culture. Per-donor CPM (raw and batch-corrected) and per-library sequencing metrics in separate sheets.

**Supplementary Table 2 | Host-gene enrichment.** For each cellular compartment (GO slim) and the SynGO synapse set: number of genes and host genes, abundance-weighted fold enrichment with donor range and permutation P, share of genes and of circRNA expression, median gene length, and length-matched and per-kb fold enrichment with permutation P (Benjamini–Hochberg). Gene-set membership.

**Supplementary Table 3 | Xenium panel.** All targets of the 480-probe panel and the negative controls: target, category, matching consensus circRNA, padlock probe sequence, ligation junction and design scores (circRNA probes, each spanning the BSJ), total transcripts and mean quality value across the ten sections, QC threshold (and the negative-control probes used to set it) and pass/fail; counts per section in a second sheet (zero counts omitted).

**Supplementary Table 4 | circRNA expression by cell class, neuronal transcriptomic subtype, functional class and fiber type (Xenium).** Per circRNA and class: cells in the class, % of cells expressing, mean counts per cell, log₂ fold change and Wilcoxon statistics versus all other cells of that level (Benjamini–Hochberg FDR), and top class (highest Wilcoxon score; Methods).

**Supplementary Table 5 | Validation reagents and results.** For the linear controls *GAPDH* and *SMARCA5* and the eight circRNAs shown in **Fig. 4**: primer sequences and expected product sizes (circRNAs, on the circular template), RT-qPCR Ct values (mean and s.d. of three technical replicates), RNase R results (R/H and enrichment relative to *GAPDH*; one RNA pool, technical replicates) and Sanger read identity at the junction and over the read.

**Supplementary Table 6 | Cross-species and culture comparison.** For each human circRNA: abundance and abundance decile, mouse and rat BSJ match (rodent junction and abundance), host-gene ortholog status, flanking-intron lengths and inverted Alu pairs within 1, 2 and 5 kb (exonic circRNAs whose back-spliced exons match an annotated transcript), and detection and abundance in cultured human DRG neurons.

**Supplementary Fig. 1 | Features of the hDRG circRNA catalog. a**, circRNA type among the 30,057 consensus circRNAs: exonic (94.8%), intronic (4.1%) and intergenic (1.0%). **b**, Host-gene biotype: % of circRNAs overlapping a same-strand gene of each biotype (a circRNA can overlap genes of several biotypes; log scale). **c**, Number of circRNAs per host gene (6,994 host genes; median 2; maximum 115, *MEG8*). **d**, Putative spliced length (sum of the back-spliced exons) of the 28,507 exonic circRNAs (median 962 nt; 62% between 200 and 1,500 nt).

**Supplementary Fig. 2 | Cell classes and post-Xenium immunostaining. a**, Three lumbar DRG sections (rows; D33, D35 and D31, one donor each) immunostained after the Xenium run and imaged on a slide scanner. Left, segmented Xenium cells colored by major cell class as in **Fig. 2c** (Unassigned, pale gray; cells per class in these sections in the key); right, the same field: DAPI (cyan), peripherin (yellow), S100B (magenta) and merge. Scale bars, 1 mm. **b**, Peripherin protein in Xenium sensory neurons by transcriptomic subtype (**Fig. 3**; Ambiguous and subtypes with < 20 neurons in a section omitted): median within-section normal score of each neuron’s mean peripherin signal; bars, mean of sections; symbols, sections; color, fiber type. **c**, Association of marker mRNAs with peripherin protein in Xenium sensory neurons (n = 12,413): Poisson regression of each gene’s counts on the within-section peripherin score, with section as a covariate and total counts as offset; bars, coefficient (log rate per s.d.); error bars, 95% CI (robust standard errors). Orange, nociceptor markers; blue, large-neuron markers. **d**, As in c, for S100B protein in non-neuronal cells (n = 182,882): satellite-glia markers (dark purple), Schwann-cell markers (light purple) and markers of other classes (gray). Neurons were excluded because widefield S100B signal over neuronal somas includes the surrounding satellite-glia sheath. All coefficients in c and d, FDR < 0.05 (Benjamini–Hochberg).

**Supplementary Fig. 3 | circRNA expression across fiber types of human DRG neurons. a**, Fiber types (Aβ, other A-fiber and C-fiber) were assigned from the transcriptomic subtypes of the 33 neuron subclusters (**Fig. 3**; Methods); subclusters with an ambiguous subtype remained ambiguous. **b**, Neuron UMAP colored by fiber type. **c**, Fiber types in section D25; numbered boxes, windows in k. Key: neurons per fiber type (A-fiber 15,290; Aβ-fiber 182; C-fiber 16,101; ambiguous 7,658). Scale bar, 1 mm. **d**, Marker genes (size, % of neurons expressing; color, mean expression scaled per gene). **e–h**, Neurons per section (e; thousands), distinct circRNAs detected (f), circRNA transcripts per cell (g) and per 100 µm² of cell area (h); bars, mean of sections; symbols, sections. **i**, circRNAs by the fiber type in which each is most enriched (two-sided Wilcoxon rank-sum test, fiber type vs all other neurons, Benjamini–Hochberg; dark, FDR < 0.05), above the most specific circRNAs per fiber type (size, % of neurons expressing; color, mean counts scaled per circRNA). **j**, **k**, *circRIMS1-0021*, *circKLHL24-0011* and *circSLC45A4-0002* (A-fiber) and *circCDYL-0005* (C-fiber) on the neuron UMAP (j; counts per cell) and in section D25 (k; windows in c): expressing neurons colored by fiber type and shaded by normalized counts (0, none; 1, highest in the section); other cells gray. Scale bar, 200 µm. n = 10 sections from 10 donors.

**Supplementary Fig. 4 | circRNA expression across functional classes of neurons. a**, The 33 neuron subclusters (**Fig. 3a**) were scored for functional marker sets (nociceptor, mechanoreceptor, proprioceptor, pruriceptor); subclusters with a best z-score < 0.5 were labeled Ambiguous. Cold- and heat-sensing neurons could not be separated from nociceptors with these markers. **b**, Neuron UMAP colored by functional class. **c**, Classes in section D25; numbered boxes, windows in **k**. Key: neurons per class (nociceptors 7,729; mechanoreceptors 2,924; proprioceptors 2,287; pruriceptors 5,860; ambiguous 20,431). **d**, Marker genes (size, % expressing; color, mean scaled per gene). **e–h**, Neurons per section, distinct circRNAs detected, circRNA transcripts per cell and per 100 µm²; bars, mean of sections; symbols, sections. **i**, circRNAs by top functional class (two-sided Wilcoxon rank-sum test vs other neurons, Benjamini–Hochberg; dark, FDR < 0.05) and the most specific per class. **j**, **k**, *circZBTB46-0001* and *circARHGAP5-0004* (nociceptor), *circSATB1-0015* (mechanoreceptor) and *circRIMS1-0021* (proprioceptor) on the UMAP (**j**) and in tissue (**k**; shading as in **Fig. 3k**). Scale bar, 200 µm. n = 10 sections from 10 donors.

**Supplementary Fig. 5 | Xenium circRNA probes measure circular transcripts independently of their host mRNAs.** The 15 QC-passing circRNAs whose host gene was also on the panel (linear probes for 14 host genes). **a**, Circular fraction in bulk RNA-seq (2B/(2B + F), batch-corrected, median over donors with 2B + F ≥ 5) vs Xenium (C/(C + L); circRNA (C) and host-mRNA (L) transcripts pooled over all cells of the ten sections; log scale). Each circRNA is detected by a single junction-spanning probe and each host mRNA by up to eight probes, so Xenium values are lower in absolute terms and ranks are compared (Spearman ρ, all 15 and without *circNF2-0001*). **b**, circRNA vs host-mRNA transcripts per cell in each of the eight major cell classes (colors); each circRNA–host pair is centered on its own mean (log₂); n = 120 pair × class values. Dashed line, slope 1 expected if circRNA signal were a constant fraction of host signal; solid line, least-squares fit. **c**, Percentage of circRNA-positive cells (all classes) with no host-mRNA transcript. †, more Xenium transcripts in total for the circRNA than for its host mRNA. n = 10 sections from 10 donors.

**Supplementary Fig. 6 | Additional conservation and culture analyses. a**, Pairwise sharing of BSJs between species with equal sample numbers (ten per species; median and 95% range of 200 random draws): % of the circRNAs of the first species with the same BSJ in the second. *, hatched: rodent circRNAs compared only with the same number of the most abundant hDRG circRNAs. **b**, Percentage of the 100 most abundant circRNAs of each species found in each of the other species (ten samples per species; median and 95% range of 200 draws). **c**, Cell-type marker genes in cultured human DRG neurons relative to DRG tissue (log₂ ratio of mean CPM, culture/tissue; pseudocount 0.5), grouped by cell class.

