## Supplementary Figures 1-6 for "Spatial mapping reveals neuron-enriched circular RNAs in the human dorsal root ganglia"

Supplementary Figures 1 to 6. Koch et al., Spatial mapping reveals neuron-enriched circular RNAs in the human dorsal root ganglia.

### Supplementary Fig. 1

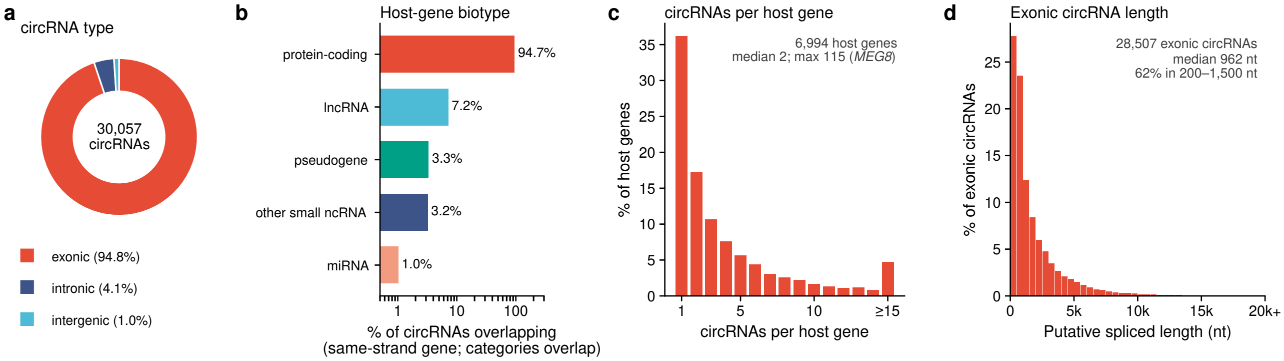

### Supplementary Fig. 2

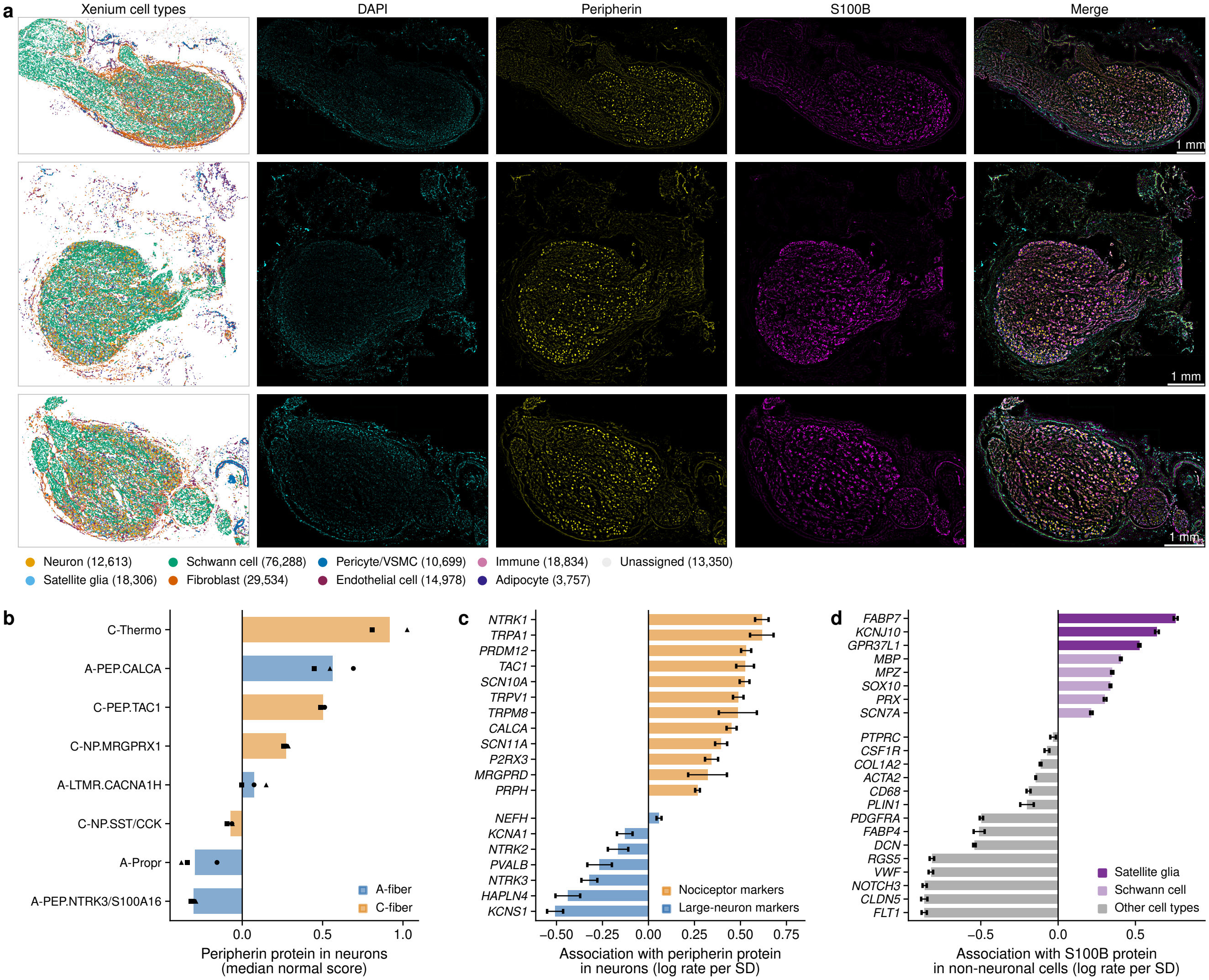

### Supplementary Fig. 3

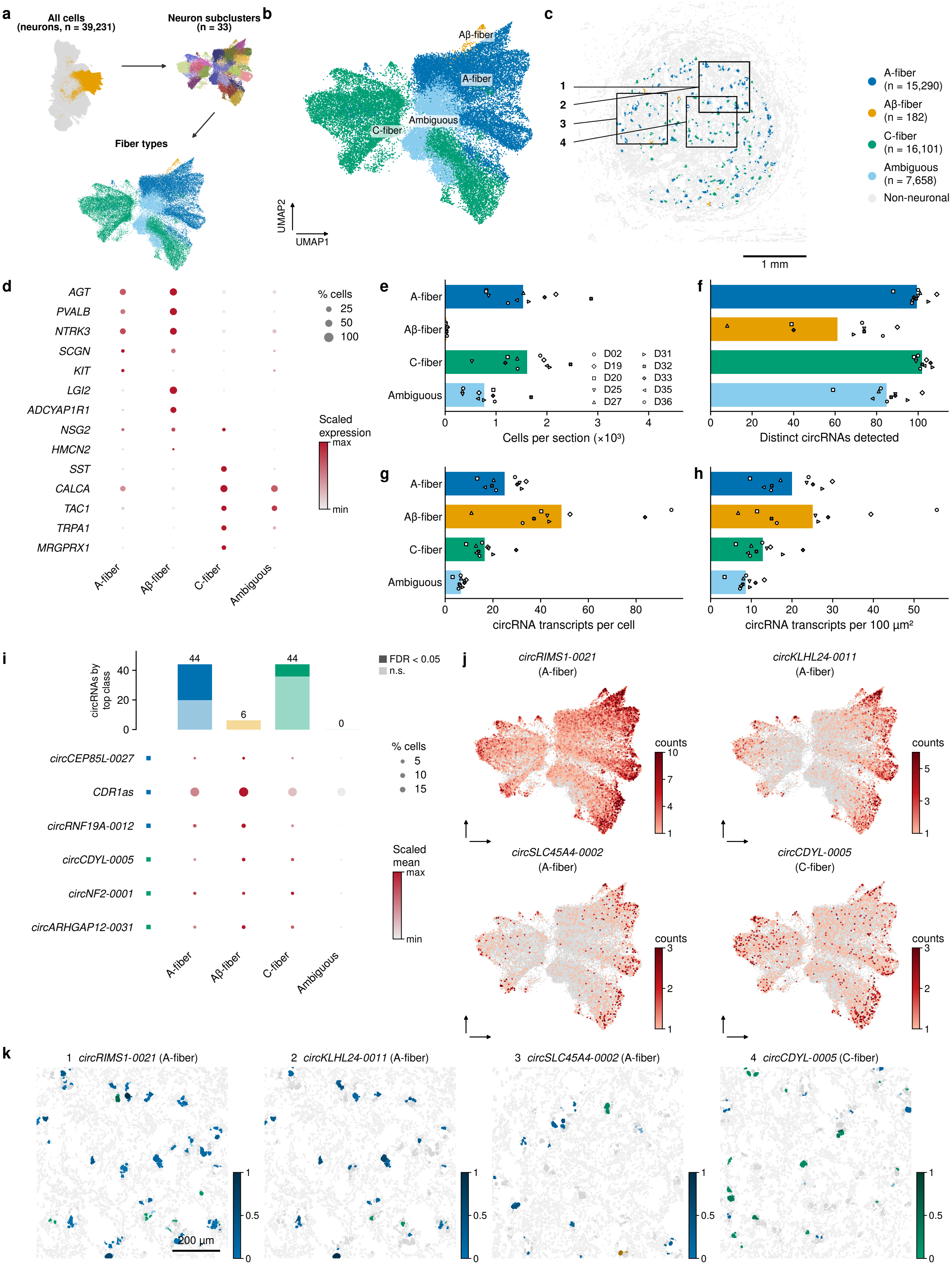

### Supplementary Fig. 4

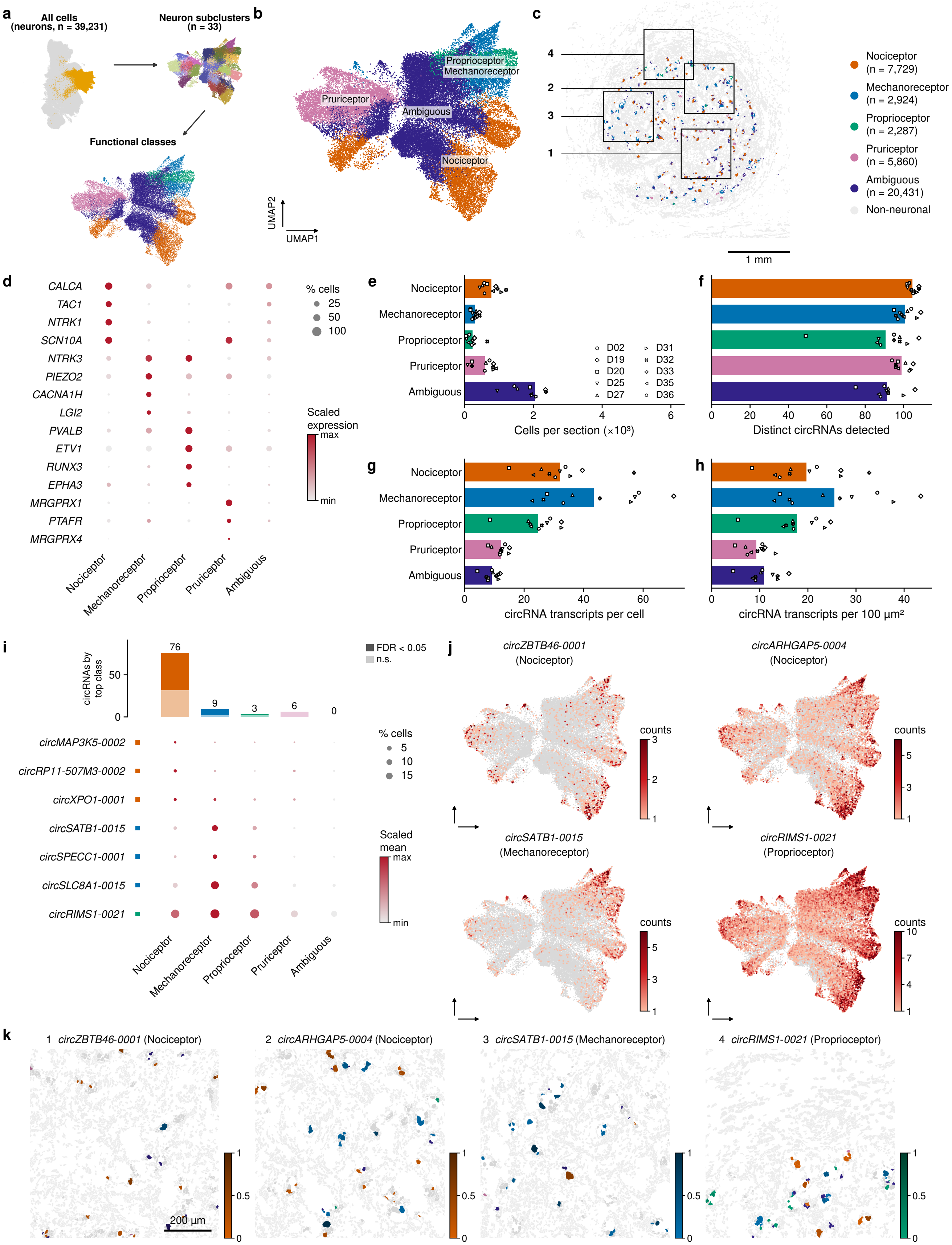

### Supplementary Fig. 5

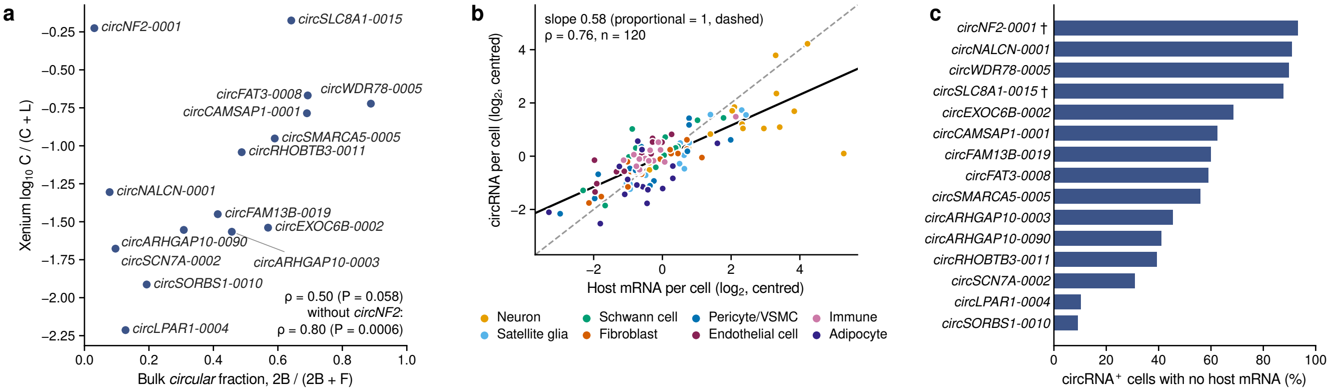

### Supplementary Fig. 6

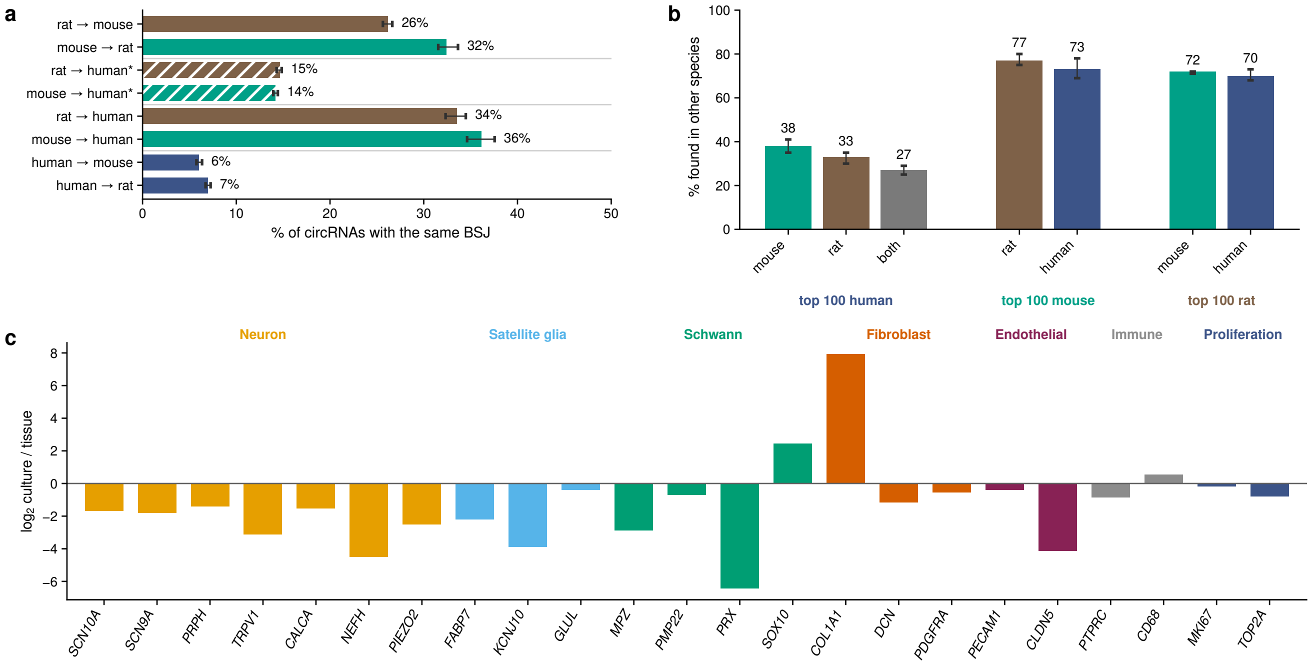

### Supplementary figure legends

**Supplementary Fig. 1 | Features of the hDRG circRNA catalog. a**, circRNA type among the 30,057 consensus circRNAs: exonic (94.8%), intronic (4.1%) and intergenic (1.0%). **b**, Host-gene biotype: % of circRNAs overlapping a same-strand gene of each biotype (a circRNA can overlap genes of several biotypes; log scale). **c**, Number of circRNAs per host gene (6,994 host genes; median 2; maximum 115, *MEG8*). **d**, Putative spliced length (sum of the back-spliced exons) of the 28,507 exonic circRNAs (median 962 nt; 62% between 200 and 1,500 nt).
